# Tissue folds organize colon lymphatics to channel interstitial outflow and promote resilience against inflammatory swelling

**DOI:** 10.64898/2026.12.14.773739

**Authors:** Rahul P. Ravindran, Drishya Iyer, Daniel D. Lee, Meghan B. Blitchington, Christopher G. Huckstep, Riley L. Telkamp, Kevin A. Telfer, Lillian A. O’Neal, Quazim A. Alayo, Rachel L. Mintz, Raphael Blain, Adrien Hallou, Deanna L. Davis, Kibeom Park, Nadav Yayon, Shashi Kumar, Alexandre Gallerand, Ahmad Hedayat, Changqing Ma, Mark H. Hoofnagle, Young-Kwon Hong, Simon Travis, Matthias Friedrich, Huaibin M. Ko, Ryan Ungaro, Chao Zhou, Jean-Frederic Colombel, Fiona M. Powrie, Mark Coles, Christopher D. Buckley, Bernd H. Zinselmeyer, Gwendalyn J. Randolph, Rafael S. Czepielewski

**Affiliations:** Department of Pathology & Immunology, Washington University in Saint Louis, Saint Louis, Missouri USA; Kennedy Institute of Rheumatology, University of Oxford, Oxford, UK; Translational Gastroenterology and Liver Unit, Nuffield Department of Medicine, University of Oxford, Oxford, UK; Cambridge Stem Cell Institute, Jeffrey Cheah Biomedical Centre, University of Cambridge, Cambridge, UK; Immunology Center of Georgia, Department of Physiology, Medical College of Georgia, Augusta University, Augusta, Georgia, USA; Department of Biomedical Engineering, Washington University in Saint Louis, Saint Louis, Missouri USA; Department of Surgery, Washington University in Saint Louis, Saint Louis, Missouri USA; Department of Surgery, Beth Israel Deaconess Medical Center, Boston, MA; NIHR Biomedical Research Centre, University of Oxford, Oxford, UK; Department of Pathology, Icahn School of Medicine at Mount Sinai, New York, NY, USA; Henry D. Janowitz Division of Gastroenterology, Department of Medicine, Icahn School of Medicine at Mount Sinai, New York, NY, USA

## Abstract

The lymphatic vasculature is essential for tissue homeostasis, yet the organization and function of colonic lymphatics remain poorly defined compared to the small intestine. Using whole-organ imaging, we show that colonic initial lymphatic vessels develop postnatally and lie beneath epithelial crypts. Crypts are part of a pre-existing macroscopic tissue landscape characterized by tent-like folds, such that prominent interstitial pockets form beneath these structures. Tracking exogenous and endogenous tracers revealed that colonic interstitial fluid outflow was not uniform but followed these same geometry-dependent drainage pathways. Moreover, colon folds spatially coordinate lymphatic vessels, blood vessels, macrophages, and lymphoid tissue, forming integrated stromal-vascular-immune reservoirs positioned to receive and concentrate interstitial cargo. In inflammation, human ulcerative colitis tissue revealed focal loss of folds at sharp boundaries between inflamed and adjacent healthy regions. Consistent with this observation, during DSS-induced colitis, folds widened in an accordion-like manner over an expanding submucosa, demonstrating that fold geometry can adapt under inflammatory stress. Together, these findings identify colon folds as anatomical scaffolds that bias lymphatic and immune organization to create specialized routes through the tissue, highlighting tissue geometry as a major organizer of colonic drainage architecture. Disruption of this framework may compromise drainage and immune positioning during inflammation.

## Introduction

As major conduits of interstitial fluid outflow from tissues, lymphatic vessels at mucosal barriers would be expected to transport pathogens, antigens, and other cargo that breach the barrier to draining lymphoid tissue^1–3^. Despite the colon’s well-characterized role as the body’s densest microbial habitat^4^ and its key role in shaping the immune response, our knowledge of the organization of the colonic lymphatic vasculature remains remarkably sparse. While recent studies have identified R-spondin-3-producing lymphatic vessels in close proximity to colonic epithelial crypts^5–8^, the three-dimensional organization of the lymphatic vasculature across the various colonic tissue layers has not been mapped at the whole-organ scale.

By contrast, the anatomic arrangement of the lymphatic vasculature in the small intestine has been appreciated for decades^9,10^, with a lymphatic vessel (lacteal) centrally positioned within each small intestinal villus in mice and humans. Lacteals are overlaid by fenestrated blood capillaries that, together with macrophages that lie between the epithelium and vasculature, take up certain cargo to indirectly govern what remains available for lacteal absorption^2,10,11^. The absorptive role of the small intestine means that interstitial fluid flow progresses from the lumen toward the lacteals, consistent with the general principle that interstitial fluid flows toward lymph outflow from a tissue space^12^. Thus, the positioning of the lymphatic lacteal at the center of a villus provides an elegant anatomical solution for fine-tuning molecular sorting and antigen handling.

The colon, in contrast, is not broadly absorptive of nutrients from the intestinal lumen, although it does absorb select small molecules like short-chain fatty acids^13^ and residual water as feces consolidate^14^. The composition of molecules enriched in colon-draining lymph is only beginning to be unraveled^15^. Moreover, the colonic epithelium, together with its thick mucus on the luminal surface, protects against luminal-to-tissue transit, in contrast to the small intestine. When luminal material does breach this barrier, sub-epithelial macrophages of the colon are positioned to limit systemic dissemination of potentially toxic molecules^16^, while so-called “isolated” lymphoid tissue is positioned to optimize host defense^17–21^. Colonic barrier breach or infection triggers inflammation originating from MAdCAM1^+^ vessels within the intestinal microcirculation in the form of immune cells and fluid^22^. However, how molecules and fluid are routed through the colonic interstitium and ultimately exit the tissue, and whether this occurs via lymphatic or blood vasculature, is poorly understood. In other organs such as the brain, anatomically pre-structured perivascular channels guide interstitial fluid toward lymphatic vessels (the glymphatic system)^1,23^, raising the possibility that specialized architectural conduits may exist in the colon.

Lymphatic vessels play central roles in interstitial fluid drainage and immune cell trafficking^24^, positioning them as potential regulators of spatial inflammation. Consistent with this idea, lymphangiogenesis has been shown to reduce disease severity in experimental models of colitis induced by inclusion of dextran sodium sulfate (DSS) in the drinking water^25^. Indeed, ulcerative colitis (UC) in humans^26^ is distinguished by continuous chronic inflammation that initiates in the rectum and extends proximally to a variable extent, denoted by sharply demarcated boundaries between inflamed and adjacent healthy tissue^26,27^. To understand whether these features of inflammatory pathology are linked to alterations in the lymphatic vasculature, systematic mapping of the colonic lymphatic organization and remodeling of the network during inflammation is needed. Thus, we set out to define the structure, function and development of the colonic lymphatic system at a whole-organ scale. We identify colon tissue folds as anatomical scaffolds that organize the lymphatic system in the colon and create geometry-dependent channels for interstitial outflow in homeostasis and during inflammation, providing a structural framework that accommodates tissue swelling, the breakdown of which may contribute to chronic inflammatory states in the colon.

## Results

### Three-dimensional mapping reveals enrichment of lymphatic vessels within colon tissue folds

We first visualized colonic lymphatic vessels in three dimensions using *Prox1*-GFP lymphatic endothelial cell reporter mice^28^ following tissue clearing and whole-mount confocal imaging. This analysis revealed two distinct lymphatic layers: a superficial mucosal-submucosal network beneath the crypts (Fig. 1a, b) and a deeper layer embedded between the circular and longitudinal muscle layers of the muscularis externa (Fig. 1c, d). Both lymphatic layers contained valves (Fig. 1b, 1d, arrowheads).

**Figure 1.**
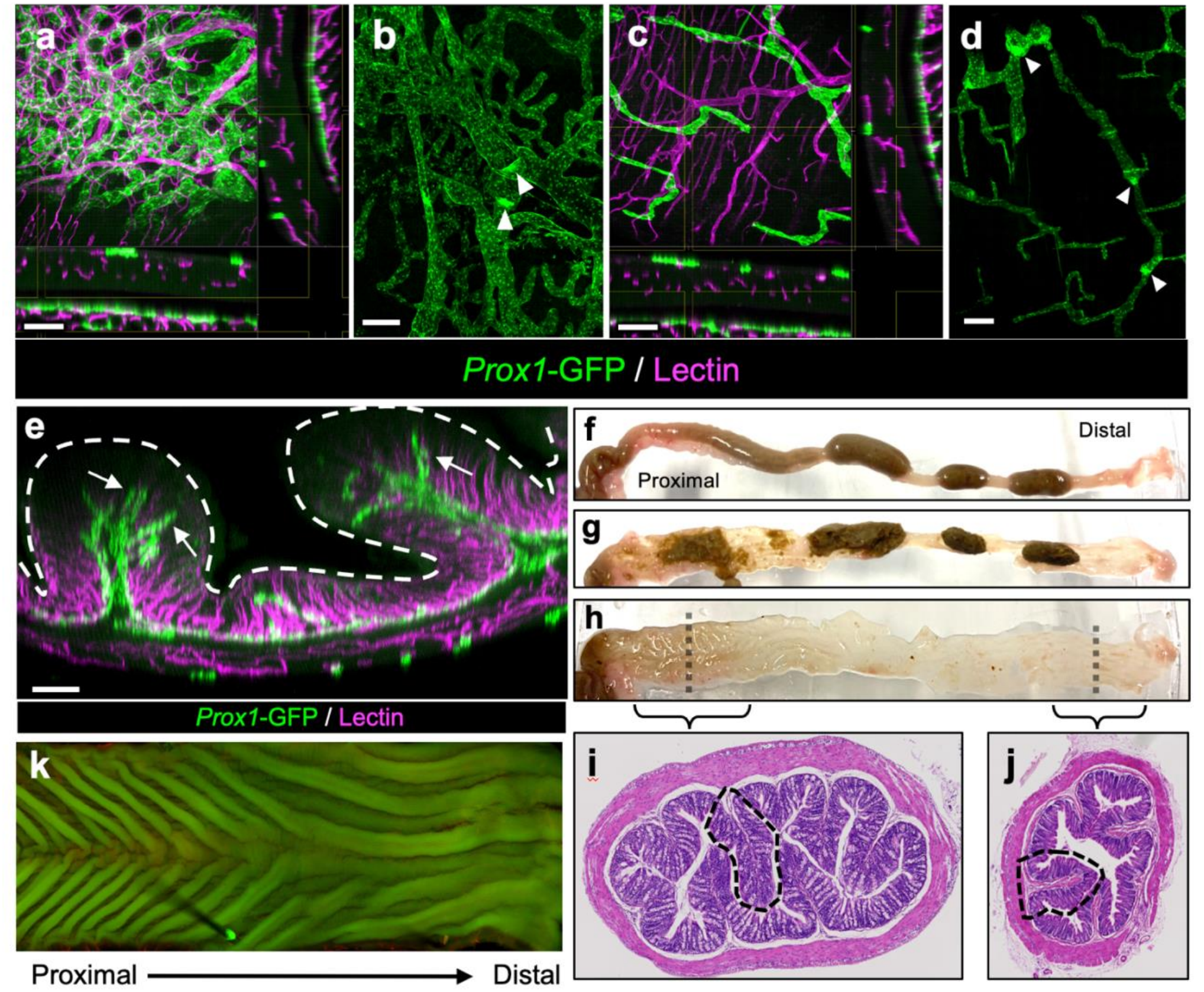
Three-dimensional mapping reveals enrichment of lymphatic vessels within colon tissue folds. **(a-e)** Whole-mount three-dimensional confocal images of cleared colon from *Prox1*-GFP reporter mice (green). Intravenous DyLight 649-tomato lectin (magenta) was administered prior to sacrifice to visualize blood vessels. Scale bars: 100 µm (**a, c**); 200 µm (**b, d**). **(a, b)** Superficial mucosal lymphatic network positioned beneath epithelial crypts. Arrowheads in (**b**) indicate intraluminal valves. **(c, d)** A deeper lymphatic network is embedded between the circular and longitudinal muscle layers of the muscularis externa. Arrowheads in (**d**) indicate intraluminal valves. **(e)** Digital cross section of the proximal colon showing non-uniform distribution of mucosal lymphatics. Regions of lymphatic enrichment (arrows) align with tissue folds. Dashed line outlines the mucosal-luminal interface. Scale bar: 100 µm. **(f-h)** Macroscopic images of the mouse colon illustrating progressive fecal compaction from proximal to distal colon: (**f**) intact colon, (**g**) opened colon with stool *in situ*, and (**h**) opened colon after stool removal, revealing the luminal surface architecture. Dotted lines indicate positions of cross-sectional histology shown in (**i**) and (**j**). **(i, j)** Representative H&E-stained cross sections from proximal (**i**) and distal (**j**) colon showing mucosal and submucosal folds (dashed outlines), which are more prominent in the proximal region. **(k)** *En face* autofluorescent stereomicroscopic view of the mid-colon opened longitudinally along the mesenteric border, illustrating differences in fold orientation along the proximal-to-distal axis within this region.

When examined using three-dimensional reconstruction over a large area, we observed that the mucosal lymphatic distribution was non-uniform. Branched lymphatic capillaries formed dense networks in discrete regions of the mucosa, extending toward the epithelium, whereas lymphatic vessels within the muscularis externa were more evenly distributed and did not connect directly to the mucosal plexus (Supplementary Videos 1 and 2). Indeed, regions of mucosal lymphatic enrichment (Fig. 1e, arrows) aligned with repeated mucosal infoldings that projected into the colonic lumen, with associated submucosal extensions (Supplementary Videos 1-2; Fig. 1e), hereafter referred to as colon tissue folds.

Enrichment of lymphatic vessels in colon folds prompted us to examine the gross tissue architecture of the colon. The mouse colon lacks teniae coli and consequently does not form haustral folds that are evident from the outside of the human colon^29^. Nonetheless, comparison of gross tissue (Fig. 1f-h) and microscopic imaging (Fig. 1i, j) of the mouse colon revealed histologically prominent folds (Fig. 1i, j), reminiscent of the plicae semilunares observed in humans^30^. These tissue folds^31^, previously described in association with distinct microbial communities^32^, were especially prominent in the proximal colon. In this region, they increase the luminal perimeter (Fig. 1i, dashed outline) and coincided with the transition point where soft fecal matter began to form a more discrete pellet, with further fecal solidification as the pellets moved distally (Fig. 1f, g). V-shaped folds in the proximal colon gave way to folds oriented in parallel to the colonic axis along most of the distal region of the colon (Fig. 1k).

Regardless of their location, colon tissue folds were ordered projections into the luminal space that coincided with regions of mucosal lymphatic enrichment. This reflected both the pleated arrangement of the folds themselves, which brought lymphatics running continuously along the crypt base into close proximity, and the presence of additional lymphatic branches that were most prominent within tissue folds (Supplementary Videos 1-2; Fig. 1e, arrows). Healthy human colons are also characterized by numerous macroscopically visible, luminal-facing folds^30,33^ that histologically consist of both mucosal and submucosal layers. These folds run anti-parallel to the longitudinal axis of the colon, differing in orientation from those observed in mice.

### Fold-associated lymphatic routing defines channels for colonic interstitial outflow

The enrichment of mucosal lymphatics within tissue folds suggested that these regions may define preferential routes for interstitial fluid drainage. Since compaction of stool was especially evident along the murine V-shaped colon folds (Fig. 1f, g), we hypothesized that folds possess significant capacity for fluid uptake and drainage, and asked whether lymphatic enrichment in colon folds facilitated water and other fluid transport. To investigate this, we performed microsurgical injections of fluorescent tracers into the interstitium of the proximal colon of anesthetized mice, including high-molecular-weight FITC-dextran (2000 kDa) (Fig. 2a) and ovalbumin (Fig. 2b, c). Outflow to draining lymph nodes was tracked in real-time via intravital microscopy (Supplementary Video 3), adapting methods first developed in our studies of the small intestine^34^.

**Figure 2.**
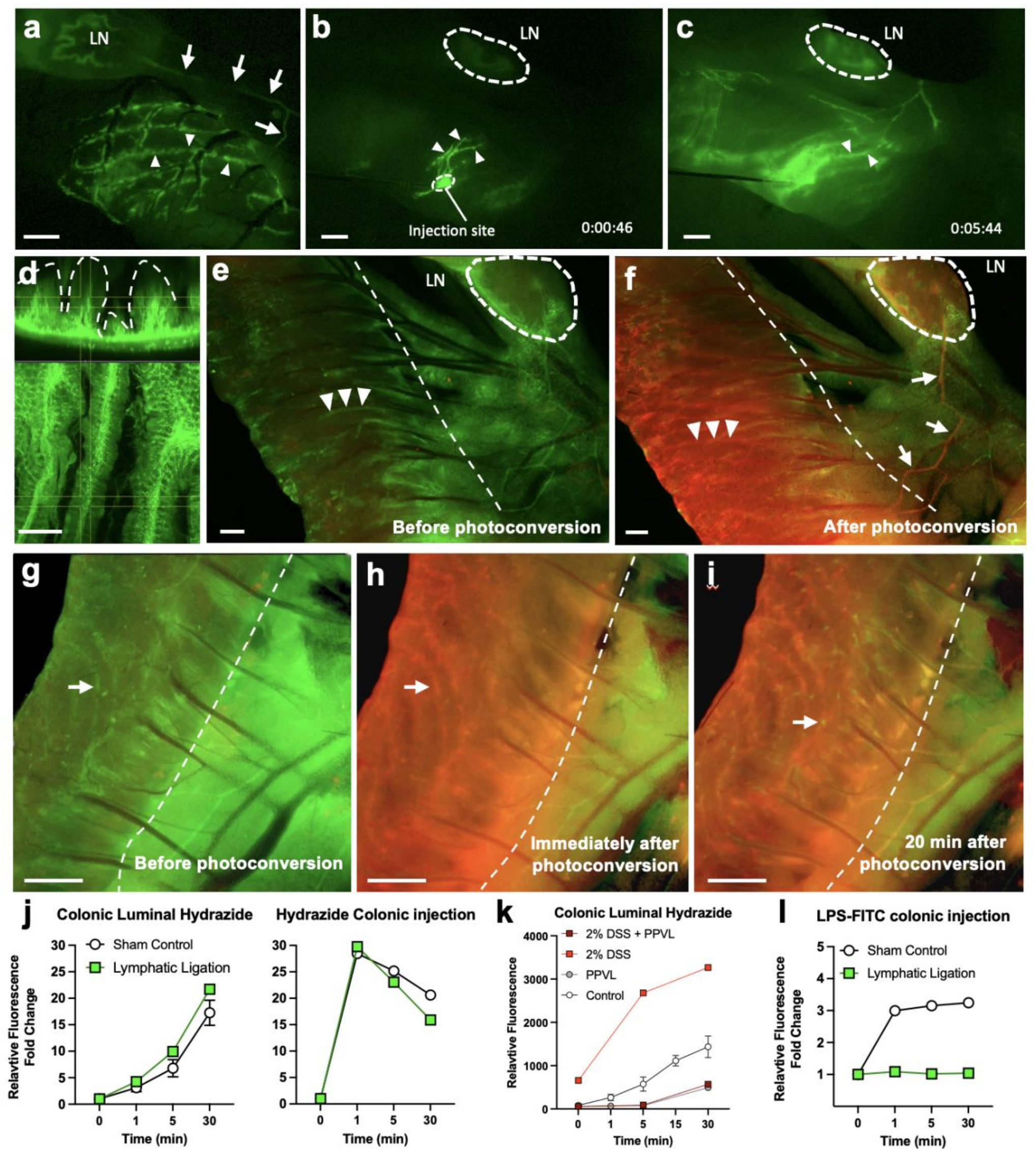
Colon interstitial outflow follows discrete fold-associated pathways. **(a)** Intravital fluorescence image following microsurgical injection of high-molecular-weight FITC-dextran (2000 kDa, green) into the proximal colon interstitium. Tracer signal outlines the tissue fold pattern (arrowheads) and progresses toward the draining mesenteric LN via mesenteric lymphatic vessels (arrows). Scale bar: 1000 µm. **(b, c)** Time-lapse frames from Supplementary Video 3, showing intravital imaging following tracer injection using a microinjector with Alexa 555-ovalbumin (OVA, green). Tracer signal advances along discrete paths (arrowheads) to the draining LN (dashed outlines), rather than dispersing uniformly. Timestamps indicate time post-injection. Scale bar: 1000 µm. **(d)** Cross-sectional confocal image of the colon following tracer injection showing accumulation (green) within pinch-like submucosal interstitial spaces beneath folds. Dashed line outlines the mucosal-luminal interface. Scale bar: 200 µm. **(e-i)** Intravital imaging of the proximal colon before (left) and after (right) luminal photoconversion of KikA1. Representative of n = 4 mice. KikGreen (GFP filter, green, unconverted) and KikRed (RFP filter, red, photoconverted) are overlaid. Dashed line marks colon-mesentery boundary. **(e, f)** Post photoconversion, KikRed signal enriched along stripe-like domains aligned with tissue folds (arrowheads). KikRed signal is observed draining into the mesenteric LN (dashed outlines) along the mesenteric lymphatic vessels (arrows). Scale bar: 1000 µm. **(g-i)** High-magnification time-lapse frames from Supplementary Video 4, showing KikA1 dynamics: (**g**) before photoconversion, KikGreen KikA1 is within a fold-associated stripe (arrow), (**h**) after photoconversion, KikRed KikA1 is in the same region (arrow), and (**i**) 20 minutes after photoconversion, a foci of reappearance of unconverted (KikGreen) KikA1 (arrow). Scale bar: 2000 µm. **(j)** Quantification of circulating hydrazide following colonic luminal administration (left) or colonic injection (right), in sham-operated and lymphatic-ligated mice, showing lymphatic-independent small molecule uptake. **(k)** Quantification of circulating hydrazide following luminal administration under control conditions, portal vein ligation, or DSS treatment, indicating blood-dependent uptake of small molecules. **(l)** Quantification of circulating LPS-FITC following colonic injection in sham-operated and lymphatic-ligated mice, indicating lymphatic-dependent transport of larger molecules. Panels (**j-l**) show representative data from individual experimental runs.

Tracer outflow proceeded along discrete stripe-like paths within the colonic tissue towards the draining mesenteric lymph node (Fig. 2a, arrow). These stripe patterns closely mirrored the V-shaped colon fold geometry, suggesting that the tracer had accumulated within fold-associated interstitial spaces. We confirmed that tracer delivery was restricted to the colonic interstitium as inadvertent luminal injection was readily distinguishable by rapid spread of fluorescence throughout the colon lumen and absence of the characteristic stripe-like pattern. Time-lapse intravital imaging using controlled injection rates confirmed reproducible stripe formation (Fig. 2b, c, arrowheads; Supplementary Video 3). Nascent stripes of flow emerged at the site of tracer injection and extended progressively in the distal direction. Cross-sectional imaging following injection revealed that these stripe patterns reflected tracer accumulation within pinch-like submucosal interstitial spaces formed by colon folds (Fig. 2d). Together, these observations indicate that colon folds serve as preferential routes of transit and act as local reservoirs that impact molecular distribution within the colonic tissue itself.

Because fluid uptake and lymph transport is directly influenced by interstitial fluid pressure^35^, microsurgical injection of tracers into the colonic interstitium can alter local pressure gradients and bias the kinetics of lymph flow. We therefore developed an *in situ* approach to visualize lymphatic drainage without perturbing the local fluid pressure by developing a novel photo-convertible apolipoprotein A1 fusion protein (KikA1) that would enable us to track the transit of endogenous high-density lipoprotein (HDL) from the colonic interstitium into the lymphatics^36^. KikA1 is distinct from our previously published photoactivatable ApoA1^37^ in that it incorporates a photoconvertible fluorophore that switches from green to red fluorescence upon light illumination, allowing us to discriminate between reporter fluorescence and background autofluorescence. We expressed KikA1 systemically via adeno-associated viral delivery and validated its function by first examining photoconversion in circulating plasma and in the liver. Since the liver is a major site of HDL production, the presence of strong green fluorescence confirmed effective incorporation of the reporter into endogenous HDL.

To visualize lymphatic drainage from the colon, we expressed KikA1 systemically and photoconverted locally within the lumen of the proximal colon. Prior to photoconversion, green fluorescence was observed in the colonic interstitium, with an apparent green stripe-like pattern (Fig. 2e, arrowheads). Following luminal photoconversion, interstitial KikA1 turned red throughout the colon, with a more intense red appearing in stripe-like patterns (Fig. 2f, arrowheads; Supplementary Video 4), reflecting the distribution observed with injected tracers, indicative of interstitial pockets beneath the colon tissue folds. Photoconverted KikA1 was detected in mesenteric lymphatic vessels (Fig. 2f, arrows) draining to mesenteric lymph nodes (Fig. 2f, dashed outline) within minutes. The presence of photoconverted KikA1 within the subcapsular sinus outlined B cell follicles with red KikA1, while the follicles themselves remained green (Fig. 2f, dashed outline). Fig. 2g and 2h depict a more magnified view of the colon before and after photoconversion, respectively. Furthermore, within 10 minutes of photoconversion, foci of green began to emerge on the background of red colonic tissue, also often along folds (Fig. 2i, arrow), consistent with entry of unconverted green KikA1 from blood occurring preferentially along folds, in keeping with their rich vascularity (Fig. 1e; Supplementary Videos 1 and 2).

Indeed, this vascularity was highly relevant to the uptake of small molecules from the colon, such as fluorescently labeled sodium hydrazide, which we utilized because of its small size (∼54 Da). Surgical lymphatic ligation to block lymph egress did not impair hydrazide transport to the systemic circulation following either colonic luminal administration (Fig. 2j, left) or direct injection into the colonic interstitium (Fig. 2j, right), demonstrating that mobilization of this small molecule to the blood occurred independently of lymphatic drainage. In contrast, ligation of the downstream venous drainage of the colon at the portal vein nearly abolished luminal hydrazide transport to the systemic circulation (Fig. 2k). These data suggest that small molecules like hydrazide, and likely water itself, predominantly rely on direct uptake into the blood circulation rather than lymphatic vessels. The hydrazide uptake was even more robust in mice with DSS-induced colitis (Fig. 2k). By comparison to hydrazide, larger molecules, like interstitial HDL (Fig. 2e-i) and FITC-conjugated lipopolysaccharide (LPS) (Fig. 2l), were mobilized from the colon via the lymphatic vasculature. This was confirmed by ligation of the colon-draining lymphatic vessels, which prevented FITC-LPS from reaching the systemic circulation (Fig. 2l).

These data suggest that lymphatic transport in the proximal colon is unlikely to be directly responsible for water removal from dehydrating feces. Instead, the colon’s undulating fold anatomy creates geometry-dependent outflow pathways that collect larger interstitial molecules within fold-associated spaces and route them along lymphatic networks.

### Colon tissue folds establish integrated compartments enriched in immune surveillance components

When we injected a tracer protein (fluorescently conjugated ovalbumin, OVA) into the colonic wall and then imaged the colon using our three-dimensional approach, we observed that at least some of the OVA accumulated along colon folds, displaying a stripe-like pattern that colocalized with LYVE1^+^ lymphatic vessels (Fig. 3a). When we identified and focused on the interstitial pocket created by colon folds, it was clear that the OVA^+^ cells were concentrated in these regions (Fig. 3b).

**Figure 3.**
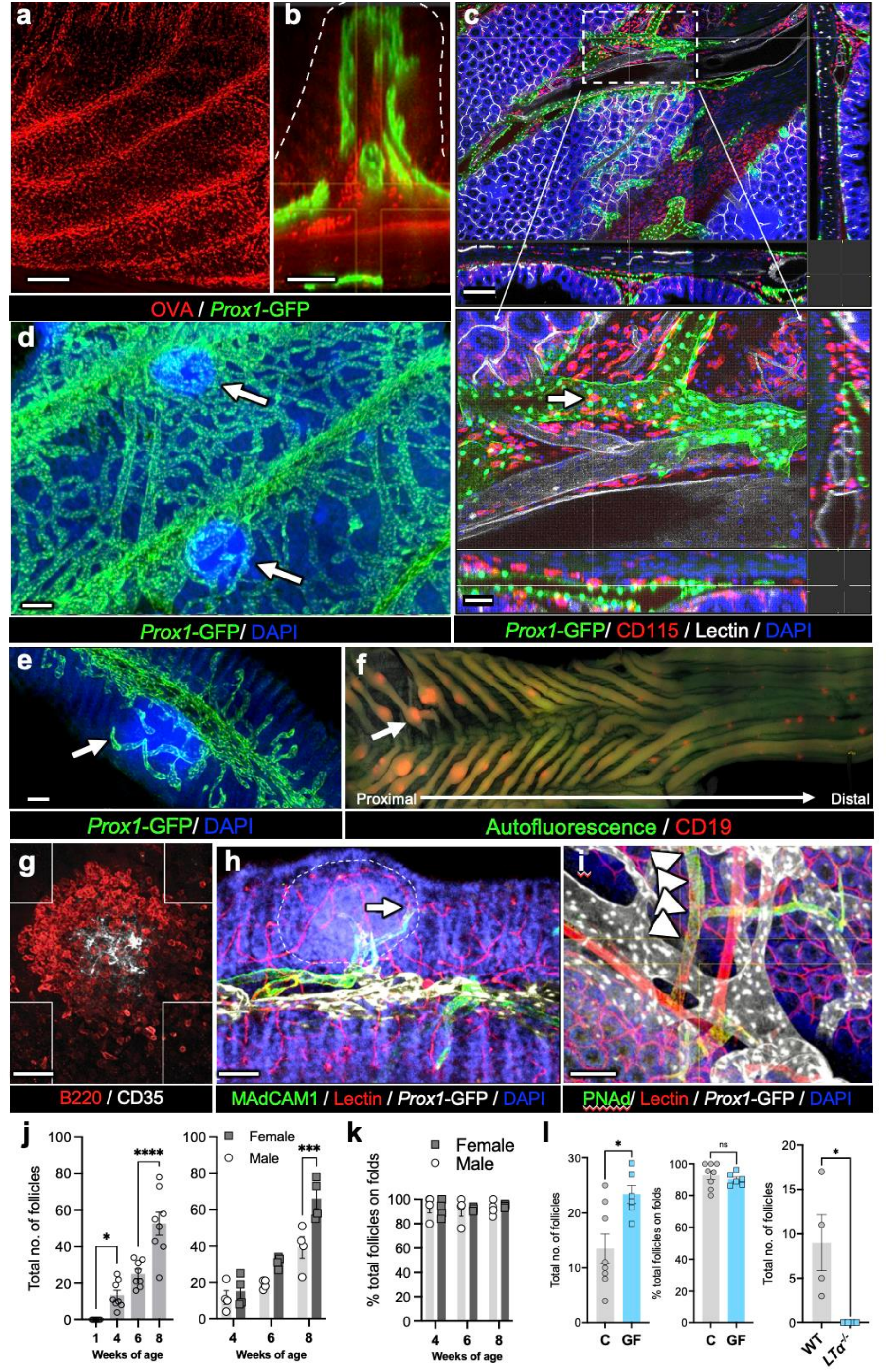
Colon tissue folds spatially organize immune and lymphoid components. **(a-e)** Whole-mount confocal microscopy images of cleared colon from *Prox1*-GFP reporter mice (green). **(a)** Representative imaging following injection of Alexa 555-ovalbumin (OVA, red) showing stripe-like accumulation along colon tissue folds. Scale bar: 200 µm. **(b)** Digital cross-sectional view of a fold highlighting OVA+ cells within lymphatic-lined fold-associated submucosal interstitial spaces. Dashed line outlines the mucosal-luminal interface. Scale bar: 100 µm. **(c)** Immunostaining of macrophage marker CD115 (red) depicting increased density within fold-associated interstitial regions. Inset shows macrophages closely apposed to lymphatic vessels, with arrowhead indicating a macrophage at the lymphatic vessel surface, as seen in Supplementary Videos 5 and 6. Scale bar: 200 µm; inset, 50 µm. **(d)** Representative image from Supplementary Video 7, depicting regions of increased nuclear density (arrows) along lymphatic-lined folds. Scale bar: 200 µm. **(e)** Lymphatic projections extend around nuclear aggregates in folds. Scale bar, 100 µm. **(f)** Stereoscopic image of *CD19*-Cre; Rosa26-tdTomato reporter (red) labeling B cell-rich lymphoid aggregates enriched in folds. **(g)** High-resolution image of fold-localized lymphoid aggregates identified by the presence of B cells (B220, red) and follicular structures (CD35, white). Scale bar: 50 µm. **(h, i)** Whole-mount confocal microscopy images depicting expression of MAdCAM1(**h**, green; scale bar, 50 µm) and PNAd (**i**, green; scale bar, 100 µm) on fold-associated blood vessels (lectin, red). In (**h**), a fold-localized lymphoid aggregate is indicated (dashed outline), with a transition point of MAdCAM1 expression (arrow). In (**i**), arrowheads highlight a PNAd-expressing blood vessel within a fold. **(j,k**) Number of lymphoid follicles **(j)** and their distribution relative to folds **(k)** quantified across age. Left, pooled data; right, same data stratified by sex **(j)**. n = 4 males, n = 4 females at each age. **(l)** Quantification of lymphoid follicles in germ-free (GF) (n = 6) vs conventional (C) (n = 8) mice (left and middle) and in lymphotoxin-deficient (LTα^-/-^) (n = 3) vs wildtype (WT) (n = 4) mice (right). Data represented as mean ± SEM. \**P* < 0.05, *** *P* < 0.001, **** *P* < 0.0001, One-way ANOVA with Sidak’s test **(j,** left), two-way ANOVA with Sidak’s test (**j,** right, and **k**), unpaired Student’s *t-*test **(l)**.

We confirmed macrophage enrichment in these pockets by immunostaining for CD115 (M-CSF receptor) (Fig. 3c; Supplementary Videos 5 and 6), highlighting macrophages closely associated with lymphatics (Fig. 3c, inset, arrowhead). Collectively, these data indicate that macrophages are strategically positioned to sample protein cargo along colon folds, suggesting that the folds represent a key anatomical path for immune surveillance.

Further extending the concept that folds served as integrated compartments for immunosurveillance, we observed regions of high nuclear density along the folds (Fig. 3d, arrows; Supplementary Video 7) that were in contact with lymphatic projections extending luminally from the crypt base (Fig. 3e, arrow). These regions were consistent with B-cell rich lymphoid aggregates, based on labeling in CD19-Cre; tdTomato reporter mice (Fig. 3f, arrow indicates an example), and staining for B220 and the germinal center-associated marker CD35 (Fig. 3g). Many of the vessels associated with these lymphoid structures and colon folds expressed mucosal cell adhesion molecule 1 (MAdCAM1) (Fig. 3h), which is broadly expressed by intestinal venules^38^ and peripheral node addressin (PNAd) (Fig. 3i) that is co-expressed by a subset of MAdCAM1+ venules^39^. These follicles developed postnatally beginning around three weeks of age, with sex differences in follicle number becoming significant at 8 weeks of age (Fig. 3j). The vast majority of them were remarkably positioned as part of the fold architecture across all ages (Fig. 3k). To determine whether postnatal factors, such as microbiome seeding and maturation, influence the development of these lymphoid follicles within colon folds, we examined germ-free mice. The absence of a gut microbiome had no impact on these parameters (Fig. 3l, left and middle). Follicles were, however, dependent upon lymphotoxin for their development (Fig. 3l, right).

Together, these findings indicate that colon folds house more than interstitial pockets lined by blood and lymphatic vessels; they are also sites of antigen uptake and immune surveillance through endocytic sampling by macrophages and surface immunoglobulin-mediated recognition by B cells. Although the development of B cell-rich lymphoid aggregates did not rely on the microbiome, we consider it likely that microbiome-derived products are routinely surveilled by the lymphoid aggregates and macrophages within the colon fold environment. While these data do not directly assess immune activation, they establish a spatial framework that positions antigen, antigen-presenting cells, and lymphatic drainage within shared fold-associated niches.

### Human colonic lymphoid follicles are hubs where colonic crypt-associated lymphatics converge

These observations in mice prompted us to examine the three-dimensional organization of the lymphatic vasculature in human colonic mucosa and its relationship with lymphoid tissue. The thicker human colon became more manageable for 3D imaging by trimming away the outer muscle layers^20^, allowing us to stain and visualize the colonic epithelial layer and the muscularis mucosae intact from the submucosal perspective (Fig. 4a-d). This approach allowed us to view the muscularis mucosae underlying colonic crypts as a continuous sheet (Fig. 4b). Lymphatic capillaries were in close contact with the muscularis mucosae and thereby the colonic crypts (Fig. 4c).

**Figure 4.**
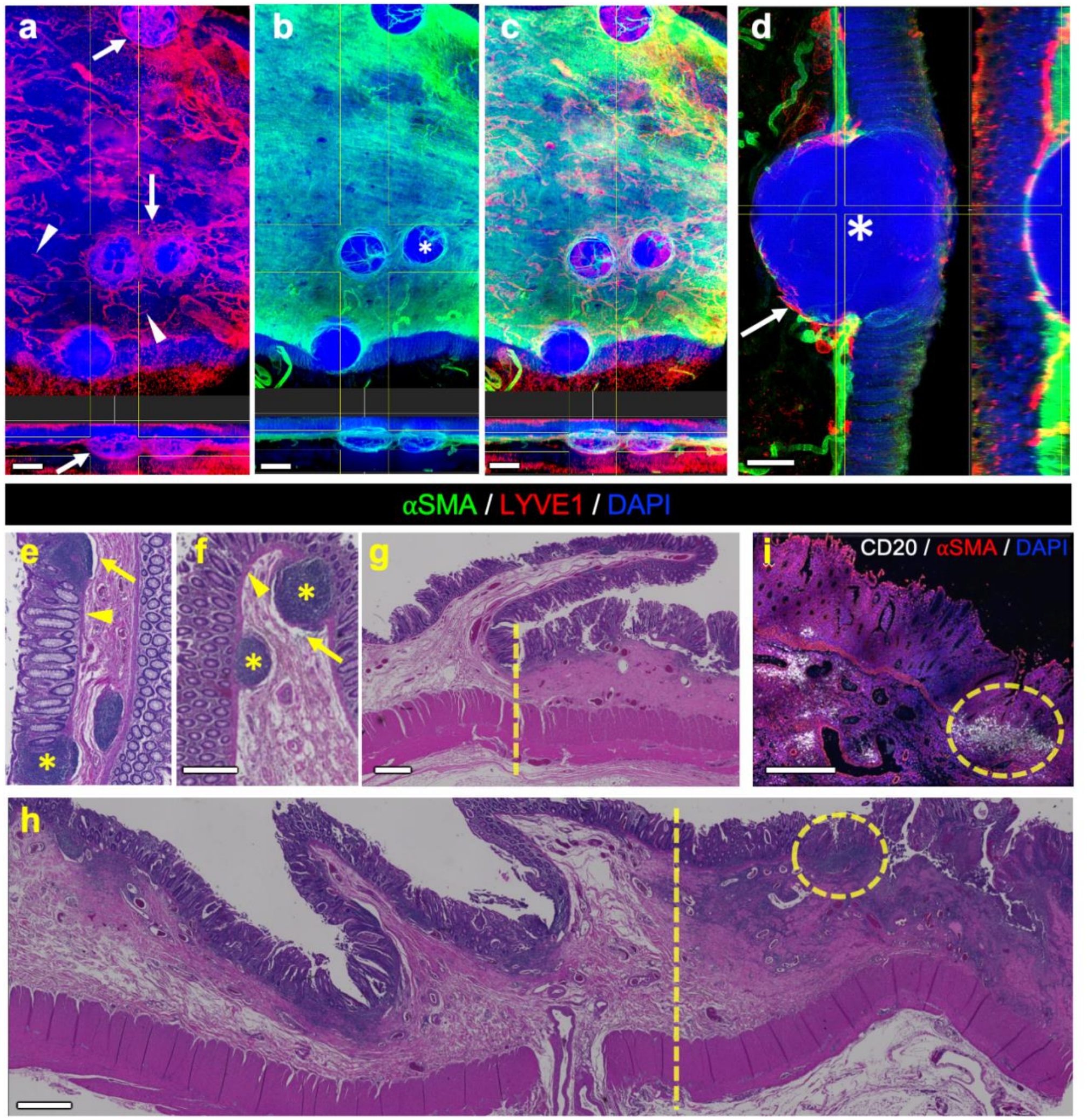
Human colonic lymphoid follicles are associated with convergence of crypt-associated lymphatics. **(a-d)** Three-dimensional confocal imaging of human colonic mucosa following removal of the outer muscle layers, showing initial lymphatics (LYVE1, red) in close association with the muscularis mucosae (aSMA, green). Blind-ended lymphatic vessels (arrowheads) appear to project toward lymphoid follicles, which are associated with focal discontinuities in the muscularis mucosae (asterisks) and a dense lymphatic vessel network at their base (arrows). Scale bars: 500 µm (**a-c)**; 200 µm (**d**). **(e, f)** H&E histological sections of healthy human colon showing lymphoid follicles extending within or positioned beneath the epithelial layer. The muscularis mucosae is indicated by arrowheads, and submucosal spaces consistent with fluid-filled compartments beneath follicles are observed within colon tissue folds (arrows). Scale bar: 400 µm. **(g, h)** Histological sections from human UC specimens showing focal flattening of colon fold architecture at demarcated disease margins (dashed lines) with a lymphoid aggregate (dashed circle) visible in (**h**). Scale bar: 500 µm.**(i)** Disruption of the muscularis mucosae in proximity to lymphoid aggregates (dashed circle) at disease margins. Scale bar, 300 µm.

Notably, blind-ended lymphatic vessels in this location (Fig. 4a, arrowheads), only appreciable with 3D imaging, appeared to consistently connect with lymphoid follicles (Fig. 4b, d, asterisks), suggesting that lymph-borne cargo is directed toward these structures. The lymphoid follicles themselves had a higher density of lymphatic vascular coverage than the outlying regions (Fig. 4a, d, arrows; Supplementary Videos 8 and 9). We also observed LYVE1^+^ cells in the submucosa that did not form vascular structures and, based on morphology and previous literature^40^, were consistent with macrophages (Fig. 4a; Supplementary Videos 8 and 9).

Some lymphoid follicles penetrated the epithelial layer toward the lumen (Fig. 4b, d, e, asterisks), fitting with previously described mucosal isolated lymphoid follicles (ILFs)^20^, whereas others were positioned at a greater distance from the epithelial surface (Fig. 4f, asterisks), fitting with previously described submucosal ILFs^20^. The muscularis mucosae (green staining in Fig. 4b-d; arrowheads in Fig. 4e, f) thinned or even became discontinuous as it approached lymphoid follicles (Fig. 4b, asterisk). Lymphatic vessels covered the base of the follicle more extensively than the muscularis mucosae. As a result, a fluid pocket was a consistent histological feature beneath each lymphoid follicle (Fig. 4e, f, arrows), which in turn was embedded within an undulating tissue fold (Fig. 4e, f).

Overall, these data indicate that lymphatic capillaries underlying human colonic crypts drain toward lymphoid follicles that are structured to collect lymph at their base and route it onward toward downstream lymph nodes in intact tissue. Within a three-dimensional lymphatic network, these follicles, commonly referred to as “isolated lymphoid follicles” in the literature^20,41,42^, are unlikely to be isolated; rather, they appear positioned as hubs that intercept interstitial fluid collecting material derived in part from fold-associated submucosal interstitial spaces, rather than solely or mainly sampling the colonic lumen. This organization supports effective immunosurveillance with potential for onward lymphatic output.

### Colon fold expansion accommodates inflammation in the submucosa

A striking feature of ulcerative colitis is that, if the disease extends in the distal-to-proximal direction, the frontier of active disease generates distinct margins that, like the colon folds, run remarkably anti-parallel to the length of the colon^43,44^. Indeed, we previously observed that the margin of active ulceration in ulcerative colitis coincided with an epithelial location that no longer retained colon folds^44^. Histological examination of additional specimens aligned with this observation (Fig. 4g, h; dashed lines separate disease margin on right from healthier tissue on the left). We also noted loss of continuity in the muscularis mucosae at the disease margin near a collection of B cells that marked a lymphoid follicle (Fig. 4h, i; collection of cells in dashed circle). These data motivated us to evaluate colon folds in relation to lymphatic organization in the context of acute experimental colitis, as prior studies had not documented the impact of colitis on colon fold architecture.

We thus proceeded with studies using the dextran sulfate sodium (DSS) model of colitis, with a 7-day treatment course. DSS-treated mice developed robust distal colonic inflammation characterized by epithelial erosion, crypt distortion, and leukocyte infiltration (Fig. 5a, b). LYVE1^+^ lymphatics were robustly evident beneath the crypts (Fig. 5c, d). Quantitative analysis confirmed significant increases in the maximum cross-sectional area of lymphatic vessels in the inflamed distal colon, along with increased maximum solidity and maximum circularity (indicating more rounded openings of lymph vessels) (Fig. 5e-g). These data are consistent with elevated lymphatic demand.

**Figure 5.**
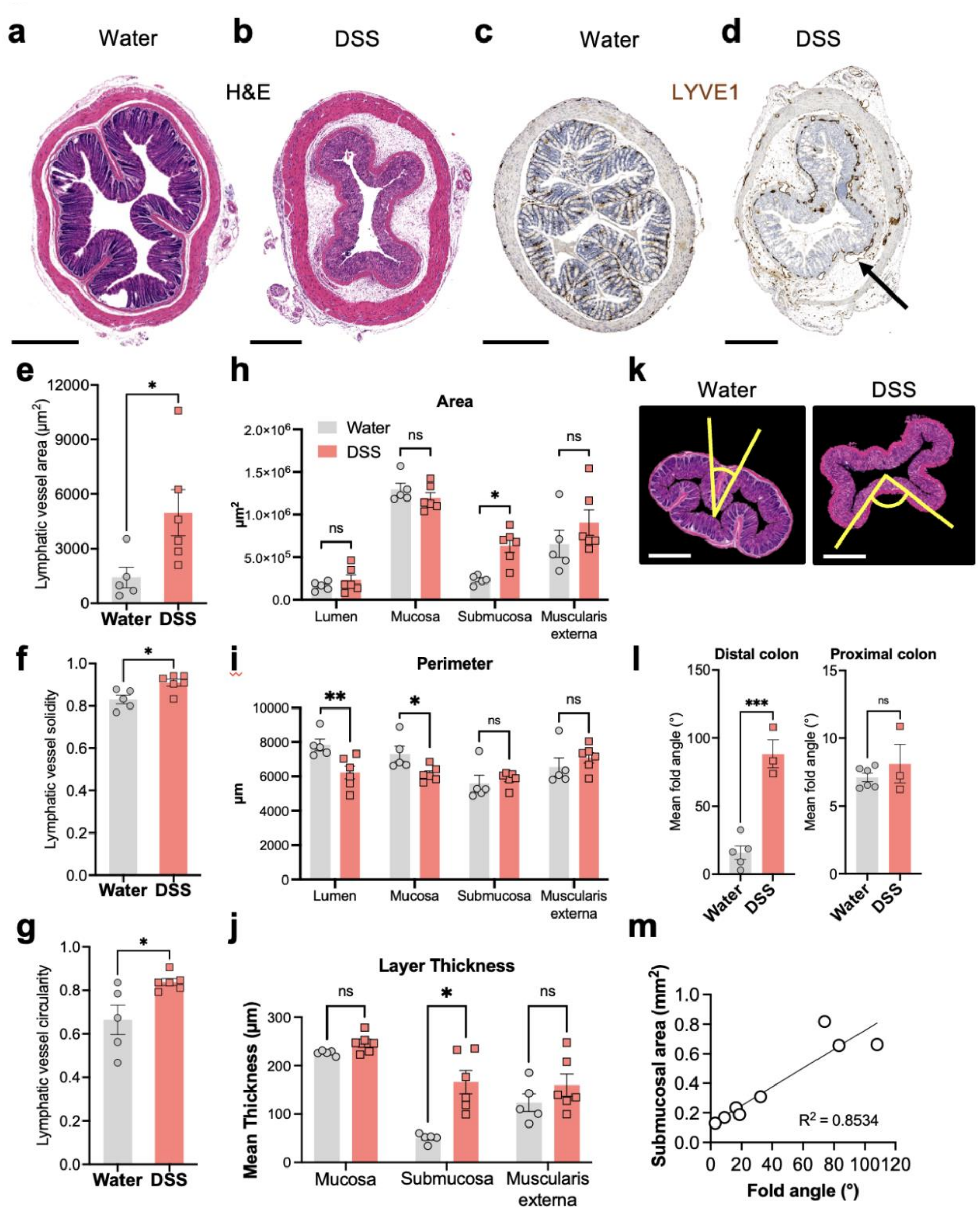
Colon tissue fold remodeling during experimental colitis. **(a,b)** Representative hematoxylin and eosin-stained (H&E) cross sections of murine distal colon under healthy conditions (**a**) and following 7 days of DSS-induced inflammation (**b**). Scale bar: 500 µm. **(c, d)** Representative immunohistochemistry images of LYVE1+ (brown) lymphatic vessels in healthy (**c**) and inflamed (**d**) distal colon. Scale bar: 500 µm. **(e-g)** Quantification of maximum lymphatic vessel area (**e**), solidity (**f**), and circularity (**g**) in water- and DSS-treated mice. Data shown as mean ± SEM from n = 5-6 mice per condition. \**P* < 0.05, unpaired Student’s *t-*test. **(h-j)** Quantification of total area, perimeter, and mean thickness across colonic layers (lumen, mucosa, submucosa, and muscularis externa) in water- and DSS-treated mice. Data shown as mean ± SEM from n=5-6 mice per condition. For each anatomical layer, an unpaired Student’s *t-*test was performed to compare water versus DSS conditions, \**P* < 0.05; \*\**P* < 0.01. **(k-l)** The mean fold angle was defined as the angle formed between the two edges (yellow lines). Scale bars: 500 µm. **(l)** Mean fold angle was quantified in the distal and proximal colon of water- and DSS-treated mice. Data shown as mean ± SEM from n = 3-6 mice per condition. \**P <* 0.05, \*\*\**P* < 0.001, unpaired Student’s *t-*test. **(m)** Correlation between colonic tissue fold angle and submucosal area, with each datapoint representing an individual animal (n = 8 mice). Pearson correlation with simple linear regression was performed, and the coefficient of determination (R²) is indicated.

We examined the impact of this treatment on the distal colon tissue folds that run parallel to the colonic axis, because the proximal colon remains largely uninflamed in this model^45^. Quantitative analysis of the colonic cross-section in these regions revealed that luminal, mucosal, and muscularis externa areas were unchanged during DSS-induced inflammation (Fig. 5h), whereas submucosal area more than doubled (Fig. 5h).

Perimeters of all the layers were only modestly changed (Fig. 5i) in comparison to the substantial and selective increase in the submucosal thickness (Fig. 5j). This was clearly linked to an adjustment in the angle of the colon folds (Fig. 5k, l), reflecting geometric exposure of what had been folded tissue. Indeed, there was a nearly linear relationship between colon fold angle and submucosal area (Fig. 5m).

These data thus indicate that colon folds, enriched in lymphatic drainage, result in a tissue architecture capable of accommodating significant submucosal edema, with lymphatic vessel-lined colon folds stretching like an accordion as a central feature of resilience. Overall, these features link fold geometry, lymphatic structure, and interstitial tissue remodeling during intestinal inflammation and suggest that loss of fold structure may be associated with a breakdown in tissue resilience which may herald more severe disease.

### Colon fold geometry precedes and supports postnatal lymphatic expansion

Given the increased submucosal tissue volume in response to DSS colitis (Fig. 5) and the principle that interstitial flow moves toward lymphatic vessels^12,46–48^ such that we would expect flow from the submucosa to be moving fluid toward the crypt base and colon lumen, we asked whether lymphatic vessels and their associated impact on interstitial flow might contribute to the generation or maintenance of colon tissue folds. To that end, we set out to study the development of lymphatics and the relationship of that development to tissue folds in the mouse colon.

Lymphatic vessels in the small intestine arise prenatally through sprouting from mesenteric lymphatics, generating a mature villus-lacteal unit before birth^49^. In contrast, the developmental timeline and mechanisms of colonic lymphatic formation remain undefined. To determine whether colon tissue folds and lymphatic vessels are established concurrently or sequentially, we performed whole-mount imaging of the colon and associated mesentery at birth (postnatal day P0). Given the prominence of colon tissue folds in the proximal colon, we focused our imaging of the small neonatal mouse colons on this region. At P0, prominent mucosal folds were already present (Fig. 6a-c, arrows). However, LYVE1+ lymphatic vessels at P0 were restricted to the adjacent mesentery and had not yet extended into the colonic wall or folds (Fig. 6b). By P3, there was a complete lymphatic system in the colon, including colon fold-associated lymphatic capillaries, submucosal lymphatic pairs, and muscularis externa vessels (Fig. 6c).

**Figure 6.**
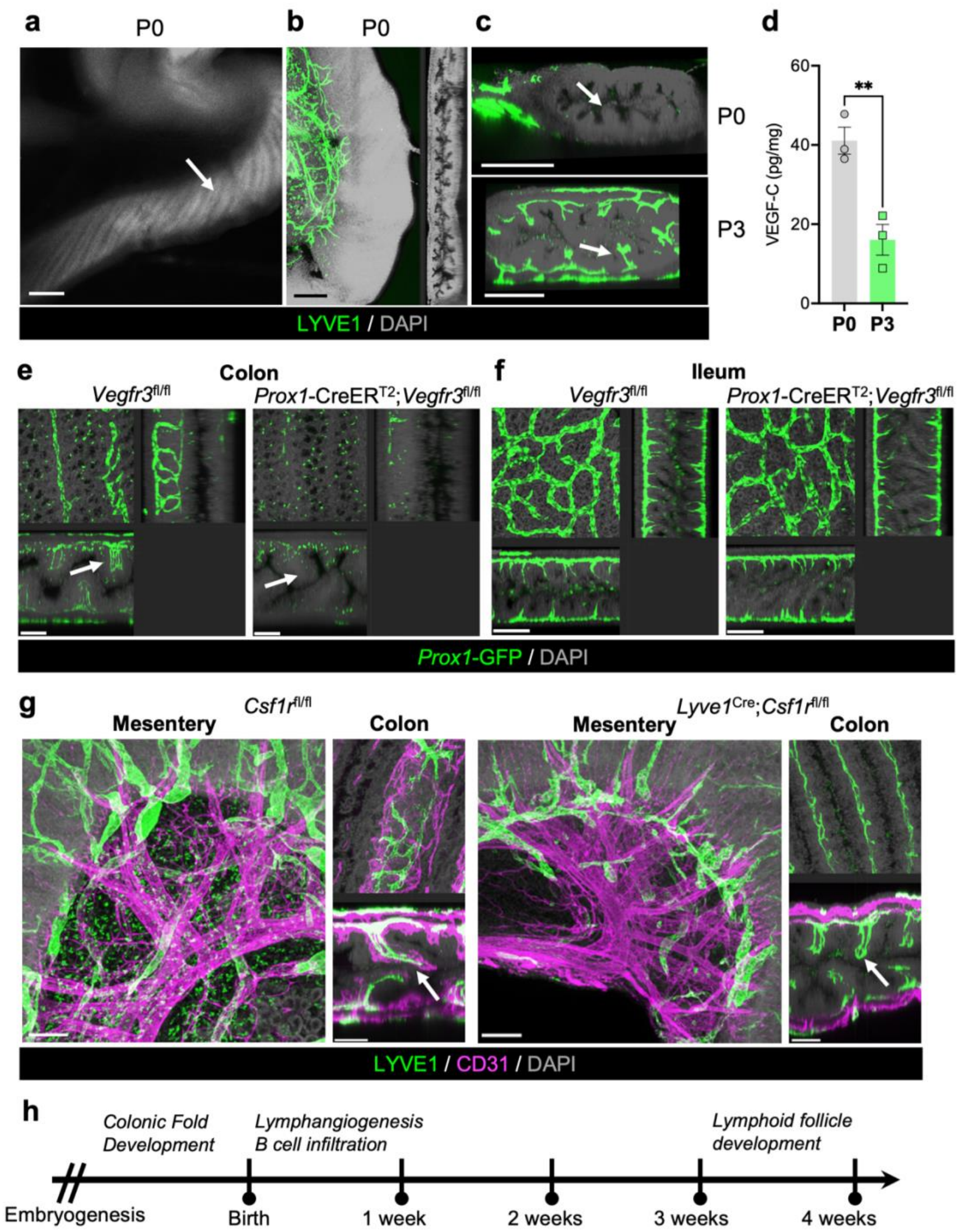
Colon tissue fold geometry precedes postnatal lymphatic expansion. **(a)** Brightfield image of the mouse proximal colon at postnatal day 0 (P0) showing mucosal tissue folds (arrow indicates an example). Scale bar: 300 µm. **(b-g)** Whole-mount confocal microscopy images. **(b)** P0 colon showing that LYVE1+ lymphatic vessels (green) are restricted to the adjacent mesentery at this stage. Scale bar: 200 µm. **(c)** Digital cross section of the proximal colon at P0 (top) and P3 (bottom) depicting persistence of tissue folds (arrows) and the emergence of LYVE1+ lymphatic vessels (green) within the colon wall by P3. Scale bar: 200 µm. **(d)** ELISA measurements of VEGF-C in P0 and P3 colon tissue lysates. Data shown as mean ± SEM from n = 3 mice per group, \*\**P* < 0.01, unpaired Student’s *t-*test. **(e-f)** Representative images following postnatal lymphatic-specific *Vegfr3* deletion (*Prox1*-CreER^T2^; *Vegfr3*^fl/fl^, right) or controls (*Vegfr3*^fl/fl^, left) showing absence of *Prox1*-GFP (green) lymphatic vessels in the colon (**e**) despite preservation of colon tissue fold architecture (arrows), and intact lymphatic vessels in the ileum (**f**). Scale bars: 100 µm. **(g)** Representative images of P5 mesenteries and colons from *Lyve1*^Cre^; *Csf1r*^fl/fl^ pups lacking LYVE1^+^ macrophages (right) and *Csf1r*^fl/fl^ controls (left). LYVE1 (green) staining shows lymphatic development, whereas CD31 (magenta) reveals fold-specific loss of blood vessel capillaries in *Lyve1*^Cre^; *Csf1r*^fl/fl^ colons. Scale bars: 150 µm for mesentery; 100 µm for colon. **(h)** Schematic summarizing the temporal relationship between colon tissue fold formation, vascular development, and lymphatic expansion during postnatal development.

Given the rapid postnatal emergence of colon lymphatics, we asked whether lymphangiogenic cues were present in the colon prior to vessel formation. During development, lymphangiogenesis is driven by VEGF-C signaling through its receptor, VEGFR3, in lymphatic endothelial tip cells at the sprouting front^50,51^. Measurements of VEGF-C in colon tissue lysate revealed significantly elevated levels of VEGF-C in the proximal colon at P0 compared to P3 (Fig. 6d), suggesting that a lymphangiogenic milieu is established in the neonatal colon prior to vessel formation, enabling rapid postnatal lymphatic expansion that is spatially organized by the pre-existing fold architecture.

To directly test whether colonic lymphatics arise through VEGFR3-dependent sprouting, we conditionally deleted *Vegfr3* postnatally using *Prox1*-CreER^T^^2^;*Vegfr3*^fl/fl^;*Prox1*-GFP mice, administering tamoxifen daily from P2-P7 and analyzing tissues at P8 (Fig. 6e). Strikingly, loss of VEGFR3 resulted in a complete absence of lymphatic vessels within the colon, including fold-associated capillaries, and submucosal and muscularis externa vessels (Fig. 6e), without disrupting colon tissue fold architecture (Fig. 6e, arrows). In contrast, lymphatic vessels in the ileum, including lacteals, were largely preserved (Fig. 6f).

These findings indicate that the selective absence of colonic tissue lymphatics was not due to incomplete Cre-mediated recombination but rather reflected the unique postnatal emergence of colonic lymphatics, rendering them sensitive to tamoxifen-induced VEGFR3 deletion during active sprouting. These data underscore the distinct property of the mouse colon mucosal lymphatics, which arise after birth, whereas colon tissue folds are already present prenatally. Thus, mucosal fold-associated lymphatic vessels are not required for the formation of colon tissue folds.

While staining for colon and mesenteric lymphatic vessels, including studies on their expression of LYVE1, we observed that LYVE1^+^ macrophages were abundant in the mesentery by birth, consistent with our previous studies in a different context^52^. LYVE1^+^ macrophages have been linked to angiogenesis^53–55^ and have been proposed to be major producers of VEGF-C^56^ with roles in lymphangiogenesis^57,58^. We thus examined mice wherein LYVE1^+^ macrophages are deleted due to lack of CSF1R (*Lyve1*^Cre^;*Csf1r*^fl/fl^). Analysis at P5 revealed that, in the absence of LYVE1^+^ macrophages, mesenteric and colonic lymphatic vessels, including the mucosal lymphatics in the tissue folds, developed normally (Fig. 6g). In control pups, the mucosal folds contained an extensive CD31^+^ blood capillary network that encased the fold-associated lymphatic vessels. Strikingly, in *Lyve1*^Cre^;*Csf1r*^fl/fl^ mice, the CD31^+^ blood capillary network within mucosal folds was completely absent (Fig. 6g, arrows), despite blood vessels in the mesentery and in the colonic submucosa and muscularis externa being largely preserved.

Taken together with the data from *Prox1*-CreER^T2^;*Vegfr3*^fl/fl^ mice treated with tamoxifen during the early postnatal period, these data indicate that colon folds form earlier than, and without reliance on, local tissue fold blood or lymphatic vessels. Collectively, these developmental observations delineate a clear temporal sequence (Fig. 6h), where colon tissue folds are formed prenatally, followed by lymphangiogenesis within the first week of life, and culminating in the development of organized lymphoid follicles by four weeks of age. This sequence illustrates that the colon folds develop independently of vascular and immune structures, which are subsequently integrated and organized within the pre-existing fold framework.

## Discussion

In this study, we identify colon tissue folds as a previously unappreciated anatomical scaffold that spatially organizes lymphatic architecture, interstitial fluid routing, and immune positioning at the mucosal barrier. By mapping the colonic lymphatic system at organ resolution and integrating functional, developmental, and inflammatory analyses, we demonstrate that tissue microanatomy and geometry are major spatial organizers of the coordination between interstitial fluid and immune signals in the colon.

Our whole-organ imaging reveals that mucosal lymphatic vessels are not uniformly distributed but are preferentially enriched within colon tissue folds. These lymphatic-rich regions align with discrete interstitial channels that direct fluid outflow toward draining lymph nodes. Functional tracer studies demonstrate that interstitial drainage follows fold-associated paths rather than uniformly moving through the tissue, indicating that fold geometry patterns directional drainage routes. These fold-associated channels concentrate both exogenously introduced tracers and endogenous macromolecules, positioning lymphatic vessels, macrophages, and lymphoid structures within shared interstitial niches that are well positioned for antigen exposure and immune surveillance.

### Geometry-associated organization of lymphatic and immune architecture

Developmental analyses support a geometry-first model of tissue organization in the colon. Colon folds are present at birth, preceding the emergence of mucosal lymphatic vessels and organized lymphoid follicles. Lymphatic vessels subsequently extend into the colonic wall and preferentially enrich within folds, followed by the appearance of lymphoid aggregates that overwhelmingly localize to these same regions. While not establishing causality, this temporal ordering indicates that fold geometry creates permissive niches for lymphatic and immune assembly.

The presence of fold-associated mature lymphoid structures in germ-free animals, which agrees with previous literature^19^ and disagrees with other studies^18^, indicates that microbial cues are not required to establish these structures. In contrast, the absence of lymphoid follicles in lymphotoxin-deficient mice confirms that lymphotoxin signaling is essential for follicle formation. These findings place tissue geometry as an early spatial constraint on immune assembly, thereby defining spatial niches that bias the emergence of lymphatic and lymphoid structures once appropriate molecular signals are present.

One implication of this developmental sequence is that tissue folds may transiently shape the interstitial environment during early postnatal life. In the absence of functional lymphatic outflow at birth, fold geometry could promote localized retention of interstitial fluid, signaling molecules, and morphogens within submucosal pinch points, as observed for VEGF-C in our results. Such local concentration may lower the threshold for focal lymphatic expansion, reinforcing spatial coupling between tissue architecture and the emergence of drainage pathways. These observations point to tissue geometry as a key factor that biases the emergence of lymphatic and immune structures during postnatal development.

### Postnatal coordination of colonic tissue architecture, lymphatic expansion, and immune organization

This study identifies a previously unknown difference in the developmental timing of the lymphatic systems in the small intestine and colon. In the small intestine, lacteals develop during embryogenesis49 and are poised to mediate chylomicron uptake from a newborn’s lipid-rich diet starting at birth. In contrast, we demonstrated that colonic lymphatics are absent at birth and develop rapidly within the first week of life, making them selectively vulnerable to postnatal perturbations. Because of this temporal distinction, we found that postnatal *Vegfr3* deletion selectively ablates colonic lymphatics while sparing the lacteals, providing a unique opportunity for future studies to interrogate colon-specific lymphatic functions without affecting lacteal-mediated lipid transport and immune surveillance.

Our data further define a developmental sequence in which colon tissue folds are established by birth, followed by rapid lymphatic expansion, and B cell infiltration during the first postnatal week, with organized B cell-rich follicles emerging by four weeks of age. These findings suggest that tissue folds serve as pre-existing anatomical niches that concentrate interstitial fluid, signaling molecules, and immune cells to support rapid lymphatic growth and lymphoid tissue development. Notably, this developmental timeline intersects with a specific postnatal interval during which luminal microbial antigens are delivered to phagocytes within the colonic lamina propria through goblet cell-associated antigen passages (GAPs)^59^. GAP-mediated antigen delivery begins around two weeks of age and extends to weaning and is required for the induction of peripheral regulatory T cells and establishing tolerance to commensal microbes^59^. The emergence of fold-enriched lymphatic networks prior to this antigen-encounter window suggests that tissue folds permit early colonic lymphatic growth, establishing drainage routes that support immune cell trafficking and tolerance induction. Future studies will leverage the *Vegfr3*-deficient mice to directly test whether disruption of colon lymphatics impairs peripheral Treg induction and tolerance to commensal microbes.

### Fold-mediated compartmentalization and inflammatory remodeling in colitis

The integration of drainage and immune positioning within tissue folds has important implications for inflammatory bowel diseases. Analysis of human ulcerative colitis specimens revealed that inflammatory margins align with fold anatomy, with focal fold flattening coinciding with ulceration and submucosal hyperemia extending along adjacent folds. In the DSS model of colitis, inflammation was accompanied by flattening of tissue folds, expansion of the submucosal compartment, and dilation of lymphatic vessels. These changes were spatially correlated, linking fold flattening, lymphatic remodeling, and tissue edema.

These observations support a model in which colon tissue folds represent structural units that govern interstitial fluid flow, coordinate immune cell entry and antigen sampling, and facilitate efficient lymphatic drainage. During inflammation, increased vascular permeability and immune cell influx elevate interstitial fluid load, which can be accommodated by the accordion-like nature of the folds that expand and thereby may aid in the resolution of inflammation. However, if lymphatic clearance capacity is exceeded, further submucosal expansion may create a feed-forward loop in which edema exacerbates architectural disruption and promotes the spread of inflammation into adjacent regions.

This concept offers a potential anatomical explanation for the sharply demarcated disease margins^26^ and disease extension characteristically seen in ulcerative colitis^27,43^. Rather than reflecting purely epithelial pathology, these features may arise from failure of a fold-encoded stromal-lymphatic system that usually buffers inflammatory stress. More broadly, we speculate that this model may help explain why inflammatory bowel disease preferentially affects regions of physiological luminal stasis, such as the rectum in ulcerative colitis^60^ and the terminal ileum in Crohn’s disease^61^, where parallel interstitial fluid stasis within folds could create zones of heightened vulnerability. Variability in disease extent in ulcerative colitis^27^ could plausibly be influenced by differences in fold architecture or fold-level resilience to inflammatory stress between individuals who undergo disease extension and those who do not.

### Lymphatic specialization and broader implications

Across organs, lymphatic specialization reflects distinct physiological requirements. Lacteals in the small intestine support lipid absorption^62,63^, while glymphatics^64,65^ and meningeal lymphatics^66^ facilitate cerebrospinal fluid clearance. The colon instead channels interstitial outflow along preformed tissue boundaries. The deeper, more uniform muscularis lymphatic network supports the concept of functional separation between mucosal and muscular drainage systems, a distinction that remains incompletely explored.

Recognition of this fold-lymphatic module may help inform therapeutic strategies in colitis. Stabilization of the fold structure, modulation of lymphangiogenic pathways, or targeted stromal-immune interventions could contribute to maintaining compartmentalization during inflammation. As novel modalities for delivering injected therapies directly into colonic tissue during colonoscopy emerge^67^, consideration of fold-organized interstitial fluid routing could be important for optimizing local therapeutic delivery.

Finally, this study describes the application of a novel tool, KikA1, for visualizing lymphatic drainage *in vivo.* Current methods for studying lymphatic transport in mice involve interstitial injection of exogenous contrast agents^68,69^ or fluorescent tracers^34,66^. While powerful, these approaches can alter local interstitial fluid pressure and consequently affect lymphatic uptake and transport. The KikA1 system circumvents this limitation by enabling *in situ* photoconversion of an endogenous HDL-associated reporter, allowing its drainage through lymphatics to be tracked without disrupting native tissue pressure gradients. As such, KikA1 complements conventional tracer-based methods and has broad utility for studying lymphatic transport under homeostatic and pathological conditions.

### Limitations and future directions

While our findings identify colon tissue folds as anatomical organizers of lymphatic and immune structure, future work will be required to define the functional consequences of modulating these systems. For example, selectively depleting colonic lymphatics and assessing fold stability during colitis, or, conversely, promoting lymphangiogenesis to determine whether fold architecture is preserved in colitis and whether this correlates with limitation of disease spread, would provide direct tests of our proposed model. Fold depletion, while conceptually attractive, would not be experimentally tractable, as colonic folds represent emergent architectural features arising from coordinated epithelial, vascular, stromal, and muscular organization rather than a discrete cellular or molecular compartment that can be selectively ablated without inducing widespread tissue injury.

This study provides a first focused anatomical and mechanistic framework for understanding colon fold function, laying the groundwork for future functional interrogation. Although the observed association between fold flattening and progression of ulcerative colitis is consistent with a causal relationship, direct experimental testing will be required to determine whether preserving fold integrity can prevent or limit inflammatory disease progression.

## Conclusion

Colon tissue folds provide a structural framework within which the specialized lymphatic network of the colon is arranged. These geometry-dependent features spatially coordinate interstitial trafficking and immune positioning, and their remodeling offers a new lens through which to understand the spread of inflammation within the colon. By mapping the colon’s lymphatic system at whole-organ resolution, we define an architectural basis for spatially specialized lymphatic organization and broaden the conceptual framework for lymphatic diversification across tissues.

## Acknowledgements and Funding

We are grateful to Mary Wohltmann for assistance with experiments, to Matt Ciorba and David Ballard for discussions, and to Zachary Papadopoulos and Jonathan Kipnis for assistance with intravital imaging. We are also grateful to the Washington University Gnotobiotic Core Facility for their expertise in gnotobiotic mouse husbandry used in this project. We thank the Augusta University Medical College of Georgia Electron Microscopy and Histology Core Facility (RRID: SCR_026810) and the Georgia Cancer Center Biorepository (RRID: SCR_027271) for their support. This work was funded by U01AI63064 from the National Institutes of Health (NIH) to GJR, NIH P01AG078106, a Synergy Award from the Kenneth Rainin Foundation to GJR and JFC. RSC was funded by a Career Development Grant (award no. 938100) from the Crohn’s and Colitis Foundation, a MIST Early Careers Scholar Award in Mucosal Immunology (NIH U01AI095608), and a Health Innovation Award (No. 20250028) from the Kenneth Rainin Foundation. RPR was funded by a Medical Research Council Clinical Research Training Fellowship (MR/V001949/1) and a Society of Mucosal Immunology Travel Award. DDL was funded by NIH grant T32HL007081 and a SPARK grant from the Department of Pathology & Immunology at Washington University. CZ was funded by NIH grant R01EB025209 and a Korea Health Industry Development Institute (KHIDI) grant via Ulsan National Institute of Science and Technology (UNIST). RLM was funded by NIH grant F30CA281124. NY was supported by the Wellcome Trust [226795/Z/22/Z]. AH and RB are supported by the Kennedy Trust for Rheumatology Research (KENN 21/22/11) and the Royal Society (ICA\R1\241311). MF was supported by an NIHR Senior Research Fellowship, a Wellcome Trust Career Development Award (225928/Z/22/Z), and the Lee Placito Medical Fund. ST, FP, MC and CB are supported by the National Institute for Health and Care Research (NIHR) Oxford Biomedical Research Centre (BRC), University of Oxford. Infrastructure for tissue collection and processing was supported by the Washington University Digestive Diseases Research Core Center NIH P30 grant DK052574. Present addresses: Université Côte d’Azur (France) for AG, Purdue Global (USA) for DDL, and Columbia University (New York, USA) for HMK.

## Methods

### Animals

Adult C57BL/6 mice and genetically modified strains were bred and maintained in individually ventilated cages under specific pathogen-free conditions in accredited animal facilities at Washington University School of Medicine, Augusta University, and the University of Oxford. In all locations, mice were housed on a 12 h light-dark cycle and had ad libitum access to standard laboratory chow. All animal procedures performed at Washington University School of Medicine and Augusta University were approved by the Animal Studies Committee (protocols 22-0433 and 2023-1104, respectively). All procedures performed at the University of Oxford were conducted in accordance with the UK Scientific Procedures Act (1986) under a Home Office-approved Project Licence by a Personal Licence holder.

The *Vegfr3*^lx^ (037678)^70^, *Lyve-1* Cre^+^ (012601)^71^, *Csf1r*^flox^ (021212)^72^, *LT*^-^ (002257)^73^, Ai9 (007909)^74^ and *CD19*cre (006785)^75^ strains were obtained from the Jackson Laboratory. *Prox1*-GFP mice were generously provided by Young-Kwon Hong^28^. *Prox1*-CreER^T2^ mice were generously provided by T. Maikenen^76^ via Material Transfer Agreement with Ximbio and CANCERTOOLS.ORG.

### Human Colon Tissue

Human colon tissue was collected by informed consent. Tissues were collected from pathology sign-out cases from healthy individuals with penetrating wounds that required surgical collection of tissue from the colon or selected by a pathologist from sign-out tissue of colectomy cases in which acute extension of ulcerative colitis were not pancolitis. They were shared with Washington University under a waiver of consent (approved by the Human Research Protection Office, protocol no. 201111038), in which tissue was de-identified by an honest broker to avoid the sharing of protected health information. 16 tissues were collected from 7 females, 9 males, with acute ulcerative colitis, with disease extension classifications of E2 (8 patients) or E3 (8 patients). Participants were not compensated. No statistical methods were used to predetermine sample sizes. Collection of pathology specimens after case sign-out from the Icahn School of Medicine at Mount Sinai received ethical approval from the Mount Sinai Institutional Review Board (no. 14-00210). This approval was made with a Waiver for Use and Disclosure of Protected Health Information. Receipt and use of these tissues was approved by the ethics committee at Washington University, Human Research Protection Office, under protocol no. 201111038, with a HIPAA waiver, with patient identifiers removed prior to sharing through an honest broker. All the ethical approvals and procedures followed the principles of the Declaration of Helsinki.

### Whole-mount immunostaining, tissue clearing, and three-dimensional histology

Whole-mount immunostaining and tissue clearing protocols followed ADAPT-3D™ Tissue Clearing (Leinco, # A630), also developed in our laboratory^77^. In brief, colons were dissected, opened longitudinally where indicated, flushed with cold PBS, and fixed overnight at 4 °C (4% paraformaldehyde for adult tissues and 2% paraformaldehyde for postnatal tissues). Following fixation, tissues were washed three times in PBS containing 10 U/mL heparin and then incubated in ADAPT:DC at room temperature until partial transparency was achieved (incubation times ranged from 1-3 days). Samples were washed and incubated overnight in blocking solution (PBS containing bovine serum albumin, serum, and detergent as specified) prior to immunolabeling. Primary antibodies were applied in blocking solution for 1-7 days with gentle agitation depending on tissue thickness, followed by extensive washing and incubation with filtered secondary antibodies where applicable. After staining, tissues were refractive index matched using ADAPT:RI.

### Surgical intravital lymphatic tracer and antibody injections

Intravital imaging was adapted from our previously described procedure^34^. In brief, mice were anesthetized with isoflurane and maintained on a temperature-controlled stage under a fluorescence stereomicroscope (Leica M205FA or Zeiss Axio Zoom.V16). The abdomen was shaved and depilated, and animals were hydrated with warmed saline subcutaneously. Following midline laparotomy, the cecum and proximal colon were gently exteriorized and secured to a SYLGARD 184 (Dow Corning, Midland, MI) base under continuous temperature-controlled PBS irrigation. Fluorescent tracers, 2000 kDa FITC-Dextran (Sigma-Aldrich, FD2000S, or Invitrogen, D7137; 5 mg/mL), OVA-AlexaFluor555 (Invitrogen; 2.5 mg/mL) or conjugated antibodies (Lyve1-AlexaFluor488, Invitrogen; 0.4 mg/mL) were injected into the colonic wall using an adapted Hamilton syringe with a 36G needle at a shallow angle to avoid luminal puncture. Injections of ∼1-2 µl were performed using a microinjector at nanolitre-per-second flow rates (Pump 11 Elite Nanomite, Harvard Apparatus). Time-lapse stereomicroscopy images were acquired at one second intervals to capture tracer movement through colonic and mesenteric lymphatic vessels and draining lymph nodes. For lymphatic ligation experiments, colon-draining mesenteric lymphatic vessels were identified under a stereomicroscope and ligated twice using 8-0 sutures, followed by cauterization between sutures. Partial portal vein ligation (PPVL) was performed as previously described^78^. In brief, mice underwent calibrated portal vein stenosis via laparotomy, with the portal vein isolated and ligated over a blunt 27-gauge needle using 6-0 silk suture, followed by removal of the needle to create a standardized constriction.

### Luminal fluid absorption assay using hydrazide

Hydrazide conjugated to AlexaFluor 647 (Thermo Fisher Scientific) was used to track fluid absorption. A stock solution (25x, 10 mg/mL) was prepared by diluting 1 mg into 100 µL of sterile distilled water and stored at −20 °C until use. The final infusion solution consisted of 0.4 mg/mL AF647 hydrazide, 10x DPBS (with Ca^2+^ and Mg^2+^, diluted 1:20), and sterile distilled water, forming a hypotonic 0.5x DPBS solution (1:1 H_2_0/DPBS) with fluorescent hydrazide. This solution was administered into the animal’s rectum at a dose of 150 µL per 20 g using a flexible plastic newborn gavage needle. To target the proximal colon specifically, a laparotomy was performed on anesthetized animals, and the gavage needle tip was secured with sutures into the proximal colon lumen to prevent spillage into other regions. Blood samples were taken over time to evaluate hydrazide absorption into the bloodstream, with fluorescence levels measured using a Cytation 5 fluorescent plate reader (BioTek).

### Generation and validation of a photoconvertible apoA1 reporter (KikA1)

To visualize endogenous interstitial macromolecular trafficking without exogenous injection, a traceable fusion protein was generated using apolipoprotein A1 (apoA1), the principal protein component of high-density lipoprotein (HDL). Human apoA1 was fused to the photoconvertible fluorescent protein Kikume Green-Red (KikGR^79^) to generate a construct that we termed KikA1 with a linker between the two fusion proteins, as previously described^37^.

The KikA1 fusion construct was inserted into an adeno-associated viral vector (AAV8) and used to transduce adult male mice, resulting in hepatic expression and systemic release of KikA1. Expression was assessed by fluorescence imaging of liver tissue, where non-photoconverted KikA1 was detected as green fluorescence surrounding hepatocytes. KikA1 fluorescence was responsive to light-mediated photoconversion, enabling conversion from green to red fluorescence. Plasma fluorescence was green prior to photoconversion and converted to red upon light exposure.

### Photoconversion and imaging of KikA1

To examine KikA1 dynamics within the colonic interstitium, a custom 0.5 mm-diameter optical fiber coupled to a 365-nm UV light source was made, with titanium dioxide rod applied to the fiber tip to diffuse emitted light. The colon was flushed with warm 1x PBS, and the custom fiber-optic tip was inserted to the proximal colon. Subsequently, three 30-second pulses of UV light were administered to photoconvert the tissue. Following photoconversion, the distribution of photoconverted KikA1 within the colon and draining lymphatic vessels was assessed using a fluorescence stereomicroscope (Leica M205FA or Zeiss Axio Zoom.V16). Photoconversion and interstitial trafficking of KikA1 in the mouse ear dermis were used as validation controls.

### Macroscopic visualization of intestinal lymphoid aggregates

For macroscopic visualization of lymphoid aggregates, the colon was excised from cecum to rectum, opened longitudinally along the mesenteric border, flushed to remove luminal contents, and pinned lumen-side up in SYLGARD-coated dishes. Tissue was fixed overnight in 4% PFA at 4 °C, washed, and optionally stained with SYTO16 nuclear dye. Whole-mounted tissue was imaged using a stereomicroscope (Leica M205FA or Zeiss Axio Zoom.V16) to visualize lymphoid aggregates prior to further sectioning or immunolabeling.

### Two-dimensional histology and immunohistochemistry

Fixed colons were dehydrated in 70% ethanol and embedded in paraffin. Paraffin-embedded sections were dewaxed and rehydrated through graded xylene and ethanol using an automated stainer. For histological analysis, H&E staining was prepared by the Augusta University Medical College of Georgia Electron Microscopy and Histology Core Facility (RRID: SCR_026810). For immunohistochemistry, antigen retrieval was performed in Target Retrieval Solution (Dako) by microwave heating for 15 minutes. Sections were cooled, washed in PBS containing 0.05% Tween-20, and blocked sequentially with 3% hydrogen peroxide, avidin/biotin blocking reagents (Vector Laboratories), and 5% bovine serum albumin supplemented with 5% appropriate serum for one hour at room temperature. Primary antibodies were applied in blocking buffer and incubated overnight at 4 °C in a humidified chamber. Sections were washed and incubated with biotinylated secondary antibodies (1:500) for two hours at room temperature, followed by avidin-HRP for 30 minutes. Signal was developed using 3,3’-diaminobenzidine (DAB) substrate (Vector Laboratories), and sections were counterstained with Mayer’s haematoxylin, dehydrated, and mounted with DPX.

### Imaging and quantitative analysis

Whole-mount cleared tissues were imaged using confocal (Seven-laser inverted Leica SP8) or light-sheet microscopy (Zeiss Lightsheet 7). Three-dimensional datasets were rendered and analyzed using Imaris (Bitplane, v10). Intravital imaging was performed using a fluorescence stereomicroscope (Leica M205FA or Zeiss Axio Zoom.V16). Brightfield imaging of histological slides were imaged at 40X magnification using the Aperio VERSA Slide Scanner (Leica Biosystems) through the Georgia Cancer Center Biorepository (RRID: SCR_027271) and were analyzed using QuPath v0.4.4^80^. For lymphoid follicle quantification, colons were opened longitudinally and imaged en face using a Zeiss Examiner Z1 widefield microscope, with multiple volumetric tile scans acquired to cover the entire length of the proximal colon. The machine-learning segmentation tool within the Imaris software package was used to generate three-dimensional surface renderings of individual follicles and the total number of rendered surfaces was used as a measure of lymphoid follicle abundance. Training was performed using supervised learning, in which a subset of lymphoid follicles was manually annotated as ‘foreground’ objects and the surrounding tissue was labeled as ‘background’. Each image was trained independently, enabling accurate foreground-background separation and object boundary delineation. Algorithm performance was initially validated on images from younger mice containing few follicles, where manual counting was feasible and could be used to verify the algorithm-generated numbers. For images with higher follicle density, rendered surfaces were visually inspected, and any rare false-positive objects were manually excluded prior to final quantification.

### Image segmentation

Images were segmented in a semi-automated manner using ImageJ (v2.16) with the wand (tracing) tool and area, perimeter, circularity, roundedness and solidity measurements were extracted.

### DSS colitis model

Acute colitis was induced by administration of 2.5% (w/v) dextran sodium sulfate (DSS; MP Biomedicals) in drinking water for seven consecutive days, changing the solution every 3 days. The control group received normal drinking water. Body weight was monitored daily, and animals were removed from the study if weight loss exceeded 20%.

### VEGF-C concentration

Colons from postnatal mice were harvested and snap frozen in liquid nitrogen. Tissues were homogenized in RIPA buffer (ThermoFisher Scientific, 89900) and total protein concentration was determined using a BCA protein assay (ThermoFisher Scientific, A65453). VEGF-C concentrations were measured using a commercially available ELISA kit (CUSABIO Life Science, CSB-E07361m) and normalized to total protein concentration.

### Inducible VEGFR3 deletion

For postnatal lymphatic-specific *Vegfr3* deletion, *Vegfr3*^fl/fl^ mice were crossed to *Prox1*-CreER^T2^ and *Prox1*-GFP mice. 100 µg of tamoxifen (20 mg/mL stock in corn oil) was administered subcutaneously every day to Cre^+^ and Cre^-^ pups from postnatal day P2 to P7.

## Statistical analysis

Unless otherwise indicated, data are presented as mean ± SEM with each data point representing an individual biological replicate. For comparisons between two groups, unpaired two-tailed Student’s *t-*test was used. For comparisons between more than two groups, one-way ANOVA followed by Sidak’s test was used. For experiments with two independent variables, two-way ANOVA followed by Sidak’s test was used. Correlations between continuous variables were assessed using Pearson correlation and simple linear regression. *P* < 0.05 was considered statistically significant.

## Antibodies

| **Name** | **Vendor** | **Catalog #** |
|---|---|---|
| Anti-LYVE1 antibody – BSA and Azide free | Abcam | ab14917 |
| Anti-Mouse VEGFR3 Antibody | R&D Systems | AF743 |
| BD Pharmingen™ Purified Rat Anti-Mouse CD21/CD35 (clone 7G6) | BD Biosciences | 553817 |
| CD45R (B220) Monoclonal Antibody (RA3-6B2) | eBioscience | 14-0452-82 |
| Cy™3 AffiniPure® Donkey Anti-Rat IgG (H+L) | Jackson Immuno Research | 712-165-153 |
| Donkey anti-Goat IgG (H+L) Cross-Adsorbed Secondary Antibody, Alexa Fluor™ 488 | Invitrogen | A11055 |
| Donkey anti-Goat IgG (H+L) Cross-Adsorbed Secondary Antibody, Alexa Fluor™ 568 | Invitrogen | A11057 |
| Donkey anti-Rabbit IgG (H+L) Highly Cross-Adsorbed Secondary Antibody, Alexa Fluor™ 488 | Invitrogen | A21206 |
| Donkey anti-Rabbit IgG (H+L) Highly Cross-Adsorbed Secondary Antibody, Alexa Fluor™ Plus 555 | Invitrogen | A32794 |
| Donkey anti-Rabbit IgG (H+L) Highly Cross-Adsorbed Secondary Antibody, Alexa Fluor™ Plus 647 | Invitrogen | A32795 |
| Donkey anti-Rat IgG (H+L) Highly Cross-Adsorbed Secondary Antibody, Alexa Fluor™ 647 | Invitrogen | A78947 |
| GFP Polyclonal Antibody, Alexa Fluor™ 488 | Invitrogen | A21311 |
| Human/Mouse/Rat CD31/PECAM-1 Antibody | R&D Systems | AF3628 |
| Mix-n-Stain™ CF<sup>®</sup>647 Dye Antibody Labeling Kits | Biotium | 92259 |
| Mouse M-CSF R/CD115 Antibody | R&D Systems | AF3818 |

| **Name** | **Vendor** | **Catalog #** |
|---|---|---|
| ADAPT-3D Tissue Clearing Kit | Leinco Technologies, Inc | A630 |
| Alexa Fluor™ 647 Hydrazide | ThermoFisher Scientific | A20502 |
| Avidin/biotin Blocking Kit | Vector Laboratories | SP-2001 |
| DAB Substrate Kit, Peroxidase (HRP), with Nickel, (3,3′-diaminobenzidine) | Vector Laboratories | SK-4100 |
| Dextran sulfate sodium salt, colitis grade (36,000 - 50,000) | MP Biomedicals | 0216011080 |
| Lycopersicon Esculentum (Tomato) Lectin (LEL, TL), DyLight 649 | Vector Laboratories | DL-1178-1 |
| Mouse Vascular Endothelial cell Growth Factor C, VEGF-C ELISA kit | CUSABIO Life Science | CSB-E07361m |
| Pierce™ BCA Protein Assay Kits | ThermoFisher Scientific | A65453 |
| RIPA Lysis and Extraction Buffer | ThermoFisher Scientific | 89900 |
| SYTO™ Green Fluorescent Nucleic Acid Stains | ThermoFisher Scientific | S7578 |
| Tamoxifen | Sigma-Aldrich | T5648-1G |

## References

1 Oliver, G., Kipnis, J., Randolph, G. J. & Harvey, N. L. The Lymphatic Vasculature in the 21(st) Century: Novel Functional Roles in Homeostasis and Disease. Cell 182, 270–296 (2020). 10.1016/j.cell.2020.06.039

2 Bernier-Latmani, J. & Petrova, T. V. Intestinal lymphatic vasculature: structure, mechanisms and functions. Nat Rev Gastroenterol Hepatol 14, 510–526 (2017). 10.1038/nrgastro.2017.79

3 Bernier-Latmani, J., Gonzάlez-Loyola, A. & Petrova, T. V. Mechanisms and functions of intestinal vascular specialization. Journal of Experimental Medicine 221 (2023). 10.1084/jem.20222008

4 McCallum, G. & Tropini, C. The gut microbiota and its biogeography. Nature Reviews Microbiology 22, 105–118 (2024). 10.1038/s41579-023-00969-0

5 Goto, N. et al. Lymphatics and fibroblasts support intestinal stem cells in homeostasis and injury. Cell Stem Cell 29, 1246–1261 e1246 (2022). 10.1016/j.stem.2022.06.013

6 Niec, R. E. et al. Lymphatics act as a signaling hub to regulate intestinal stem cell activity. Cell Stem Cell 29, 1067–1082 e1018 (2022). 10.1016/j.stem.2022.05.007

7 Palikuqi, B. et al. Lymphangiocrine signals are required for proper intestinal repair after cytotoxic injury. Cell Stem Cell 29, 1262–1272 e1265 (2022). 10.1016/j.stem.2022.07.007

8 Ogasawara, R. et al. Intestinal Lymphatic Endothelial Cells Produce R-Spondin3. Sci Rep 8, 10719 (2018). 10.1038/s41598-018-29100-7

9 Schmid-Schonbein, G. W. Microlymphatics and lymph flow. Physiol Rev 70, 987–1028 (1990). 10.1152/physrev.1990.70.4.987

10 Tso, P., Bernier-Latmani, J., Petrova, T. V. & Liu, M. Transport functions of intestinal lymphatic vessels. Nat Rev Gastroenterol Hepatol 22, 127–145 (2025). 10.1038/s41575-024-00996-z

11 Chang, S. Y. et al. Circulatory antigen processing by mucosal dendritic cells controls CD8(+) T cell activation. Immunity 38, 153–165 (2013). 10.1016/j.immuni.2012.09.018

12 Boardman, K. C. & Swartz, M. A. Interstitial flow as a guide for lymphangiogenesis. Circ Res 92, 801–808 (2003). 10.1161/01.RES.0000065621.69843.49

13 Ruppin, H., Bar-Meir, S., Soergel, K. H., Wood, C. M. & Schmitt, M. G., Jr. Absorption of short-chain fatty acids by the colon. Gastroenterology 78, 1500–1507 (1980).

14 Anbazhagan, A. N., Priyamvada, S., Alrefai, W. A. & Dudeja, P. K. Pathophysiology of IBD associated diarrhea. Tissue Barriers 6, e1463897 (2018). 10.1080/21688370.2018.1463897

15 Nanaware, P. P. et al. Role of the afferent lymph as an immunological conduit to analyze tissue antigenic and inflammatory load. Cell Rep 43, 114311 (2024). 10.1016/j.celrep.2024.114311

16 Chikina, A. S. et al. Macrophages Maintain Epithelium Integrity by Limiting Fungal Product Absorption. Cell 183, 411–428 e416 (2020). 10.1016/j.cell.2020.08.048

17 O’Leary, A. D. & Sweeney, E. C. Lymphoglandular complexes of the colon: structure and distribution. Histopathology 10, 267–283 (1986). 10.1111/j.1365-2559.1986.tb02481.x

18 Bouskra, D. et al. Lymphoid tissue genesis induced by commensals through NOD1 regulates intestinal homeostasis. Nature 456, 507–510 (2008). 10.1038/nature07450

19 Donaldson, D. S., Bradford, B. M., Artis, D. & Mabbott, N. A. Reciprocal regulation of lymphoid tissue development in the large intestine by IL-25 and IL-23. Mucosal Immunol 8, 582–595 (2015). 10.1038/mi.2014.90

20 Fenton, T. M. et al. Immune Profiling of Human Gut-Associated Lymphoid Tissue Identifies a Role for Isolated Lymphoid Follicles in Priming of Region-Specific Immunity. Immunity 52, 557–570 e556 (2020). 10.1016/j.immuni.2020.02.001

21 Bos, A., van Egmond, M. & Mebius, R. The role of retinoic acid in the production of immunoglobulin A. Mucosal Immunol 15, 562–572 (2022). 10.1038/s41385-022-00509-8

22 Zundler, S., Becker, E., Schulze, L. L. & Neurath, M. F. Immune cell trafficking and retention in inflammatory bowel disease: mechanistic insights and therapeutic advances. Gut 68, 1688–1700 (2019). 10.1136/gutjnl-2018-317977

23 Nedergaard, M. Neuroscience. Garbage truck of the brain. Science 340, 1529–1530 (2013). 10.1126/science.1240514

24 Randolph, G. J., Ivanov, S., Zinselmeyer, B. H. & Scallan, J. P. The Lymphatic System: Integral Roles in Immunity. Annual Review of Immunology 35, 31–52 (2017). 10.1146/annurev-immunol-041015-055354

25 D’Alessio, S. et al. VEGF-C-dependent stimulation of lymphatic function ameliorates experimental inflammatory bowel disease. J Clin Invest 124, 3863–3878 (2014). 10.1172/JCI72189

26 Kucharzik, T. et al. ECCO-ESGAR-ESP-IBUS Guideline on Diagnostics and Monitoring of Patients with Inflammatory Bowel Disease: Part 1: initial diagnosis, monitoring of known inflammatory bowel disease, detection of complications. Journal of Crohn’s and Colitis 19 (2025). 10.1093/ecco-jcc/jjaf106

27 Roda, G. et al. Systematic review with meta-analysis: proximal disease extension in limited ulcerative colitis. Alimentary Pharmacology & Therapeutics 45, 1481–1492 (2017). 10.1111/apt.14063

28 Choi, I. et al. Visualization of lymphatic vessels by Prox1-promoter directed GFP reporter in a bacterial artificial chromosome-based transgenic mouse. Blood 117, 362–365 (2011). 10.1182/blood-2010-07-298562

29 Hawkins, C. F. & Hardy, T. L. On the nature of the haustration of the colon. Journal of the Faculty of Radiologists 2, 95–98 (1950). 10.1016/S0368-2242(50)80057-X

30. Noffsinger, A. Fenoglio-Preiser’s Gastrointestinal Pathology. 4 edn, (2017).

31 Wang, L., Yuan, P. Q., Challis, C., Ravindra Kumar, S. & Tache, Y. Transduction of Systemically Administered Adeno-Associated Virus in the Colonic Enteric Nervous System and c-Kit Cells of Adult Mice. Front Neuroanat 16, 884280 (2022). 10.3389/fnana.2022.884280

32 Nava, G. M., Friedrichsen, H. J. & Stappenbeck, T. S. Spatial organization of intestinal microbiota in the mouse ascending colon. ISME J 5, 627–638 (2011). 10.1038/ismej.2010.161

33 Huizinga, J. D., Pervez, M., Nirmalathasan, S. & Chen, J. H. Characterization of haustral activity in the human colon. Am J Physiol Gastrointest Liver Physiol 320, G1067–G1080 (2021). 10.1152/ajpgi.00063.2021

34 Czepielewski, R. S. et al. Ileitis-associated tertiary lymphoid organs arise at lymphatic valves and impede mesenteric lymph flow in response to tumor necrosis factor. Immunity 54, 2795–2811 e2799 (2021). 10.1016/j.immuni.2021.10.003

35 Scallan, J. P. et al. Independent and interactive effects of preload and afterload on the pump function of the isolated lymphangion. American Journal of Physiology-Heart and Circulatory Physiology 303, H809–H824 (2012). 10.1152/ajpheart.01098.2011

36 Randolph, G. J. & Miller, N. E. Lymphatic transport of high-density lipoproteins and chylomicrons. J Clin Invest 124, 929–935 (2014). 10.1172/JCI71610

37 Huang, L. H. et al. Interleukin-17 Drives Interstitial Entrapment of Tissue Lipoproteins in Experimental Psoriasis. Cell Metab 29, 475–487 e477 (2019). 10.1016/j.cmet.2018.10.006

38 Briskin, M. et al. Human mucosal addressin cell adhesion molecule-1 is preferentially expressed in intestinal tract and associated lymphoid tissue. Am J Pathol 151, 97–110 (1997).

39 Streeter, P. R., Berg, E. L., Rouse, B. T., Bargatze, R. F. & Butcher, E. C. A tissue-specific endothelial cell molecule involved in lymphocyte homing. Nature 331, 41–46 (1988). 10.1038/331041a0

40 Domanska, D. et al. Single-cell transcriptomic analysis of human colonic macrophages reveals niche-specific subsets. J Exp Med 219 (2022). 10.1084/jem.20211846

41 Buettner, M. & Lochner, M. Development and Function of Secondary and Tertiary Lymphoid Organs in the Small Intestine and the Colon. Front Immunol 7, 342 (2016). 10.3389/fimmu.2016.00342

42 Knoop, K. A., Butler, B. R., Kumar, N., Newberry, R. D. & Williams, I. R. Distinct Developmental Requirements for Isolated Lymphoid Follicle Formation in the Small and Large Intestine: RANKL Is Essential Only in the Small Intestine. The American Journal of Pathology 179, 1861–1871 (2011). 10.1016/j.ajpath.2011.06.004

43 Argmann, C. et al. Molecular Characterization of Limited Ulcerative Colitis Reveals Novel Biology and Predictors of Disease Extension. Gastroenterology 161, 1953–1968 e1915 (2021). 10.1053/j.gastro.2021.08.053

44 Uzzan, M. et al. Ulcerative colitis is characterized by a plasmablast-skewed humoral response associated with disease activity. Nat Med 28, 766–779 (2022). 10.1038/s41591-022-01680-y

45 Chassaing, B., Aitken, J. D., Malleshappa, M. & Vijay-Kumar, M. Dextran Sulfate Sodium (DSS)-Induced Colitis in Mice. Current Protocols in Immunology 104, 15.25.11–15.25.14 (2014). 10.1002/0471142735.im1525s104

46 Swartz, M. A. & Fleury, M. E. Interstitial Flow and Its Effects in Soft Tissues. Annual Review of Biomedical Engineering 9, 229–256 (2007). 10.1146/annurev.bioeng.9.060906.151850

47 Griffith, L. G. & Swartz, M. A. Capturing complex 3D tissue physiology in vitro. Nature Reviews Molecular Cell Biology 7, 211–224 (2006). 10.1038/nrm1858

48 Shields, J. D. et al. Autologous Chemotaxis as a Mechanism of Tumor Cell Homing to Lymphatics via Interstitial Flow and Autocrine CCR7 Signaling. Cancer Cell 11, 526–538 (2007). 10.1016/j.ccr.2007.04.020

49 Kim, K. E., Sung, H.-K. & Koh, G. Y. Lymphatic development in mouse small intestine. Developmental Dynamics 236, 2020–2025 (2007). 10.1002/dvdy.21200

50 Karkkainen, M. J. et al. Vascular endothelial growth factor C is required for sprouting of the first lymphatic vessels from embryonic veins. Nature Immunology 5, 74–80 (2004). 10.1038/ni1013

51 Dellinger, M. T., Hunter, R. J., Bernas, M. J., Witte, M. H. & Erickson, R. P. Chy-3 mice are Vegfc haploinsufficient and exhibit defective dermal superficial to deep lymphatic transition and dermal lymphatic hypoplasia. Developmental Dynamics 236, 2346–2355 (2007). 10.1002/dvdy.21208

52 Zhang, N. et al. LYVE1+ macrophages of murine peritoneal mesothelium promote omentum-independent ovarian tumor growth. J Exp Med 218 (2021). 10.1084/jem.20210924

53 Cho, C. H. et al. Angiogenic role of LYVE-1-positive macrophages in adipose tissue. Circ Res 100, e47–57 (2007). 10.1161/01.RES.0000259564.92792.93

54 Opzoomer, J. W. et al. Macrophages orchestrate the expansion of a proangiogenic perivascular niche during cancer progression. Sci Adv 7, eabg9518 (2021). 10.1126/sciadv.abg9518

55 Moura Silva, H., et al. c-MAF-dependent perivascular macrophages regulate diet-induced metabolic syndrome. Sci Immunol 6, eabg7506 (2021). 10.1126/sciimmunol.abg7506

56. Suh, S. H., et al. Gut microbiota regulates lacteal integrity by inducing VEGF-C in intestinal villus macrophages. The EMBO Reports 20, EMBR201846927 (2019). 10.15252/embr.201846927

57 Cahill, T. J. et al. Tissue-resident macrophages regulate lymphatic vessel growth and patterning in the developing heart. Development 148 (2021). 10.1242/dev.194563

58 Ochsenbein, A. M. et al. Regulation of lymphangiogenesis in the diaphragm by macrophages and VEGFR-3 signaling. Angiogenesis 19, 513–524 (2016). 10.1007/s10456-016-9523-8

59 Knoop, K. A. et al. Microbial antigen encounter during a preweaning interval is critical for tolerance to gut bacteria. Science Immunology 2, eaao1314 (2017). 10.1126/sciimmunol.aao1314

60 Dignass, A. et al. Second European evidence-based consensus on the diagnosis and management of ulcerative colitis Part 1: Definitions and diagnosis. Journal of Crohn’s and Colitis 6, 965–990 (2012). 10.1016/j.crohns.2012.09.003

61 Roda, G. et al. Crohn’s disease. Nature Reviews Disease Primers 6, 22 (2020). 10.1038/s41572-020-0156-2

62 Bernier-Latmani, J. et al. DLL4 promotes continuous adult intestinal lacteal regeneration and dietary fat transport. The Journal of Clinical Investigation 125, 4572–4586 (2015). 10.1172/JCI82045

63 Cifarelli, V. & Eichmann, A. The Intestinal Lymphatic System: Functions and Metabolic Implications. Cellular and Molecular Gastroenterology and Hepatology 7, 503–513 (2019). 10.1016/j.jcmgh.2018.12.002

64 Rasmussen, M. K., Mestre, H. & Nedergaard, M. Fluid transport in the brain. Physiological Reviews 102, 1025–1151 (2022). 10.1152/physrev.00031.2020

65 Iliff, J. J. et al. A paravascular pathway facilitates CSF flow through the brain parenchyma and the clearance of interstitial solutes, including amyloid β. Science translational medicine 4, 147ra111-147ra111 (2012). 10.1126/scitranslmed.3003748

66 Louveau, A. et al. Structural and functional features of central nervous system lymphatic vessels. Nature 523, 337–341 (2015). 10.1038/nature14432

67 Atreya, R. et al. Submucosal Injection of the RNA Oligonucleotide GUT-1 in Active Ulcerative Colitis Patients: A Randomized, Double-Blind, Placebo-Controlled Phase 2a Induction Trial. Journal of Crohn’s and Colitis 18, 406–415 (2024). 10.1093/ecco-jcc/jjad162

68 Kobayashi, H. et al. Lymphatic Drainage Imaging of Breast Cancer in Mice by Micro-Magnetic Resonance Lymphangiography Using a Nano-Size Paramagnetic Contrast Agent. JNCI: Journal of the National Cancer Institute 96, 703–708 (2004). 10.1093/jnci/djh124

69 Sena, L. M. et al. Magnetic Resonance Lymphangiography with A Nano-Sized Gadolinium-Labeled Dendrimer in Small and Large Animal Models. Nanomedicine 5, 1183–1191 (2010). 10.2217/nnm.10.70

70 Haiko, P. et al. Deletion of Vascular Endothelial Growth Factor C (VEGF-C) and VEGF-D Is Not Equivalent to VEGF Receptor 3 Deletion in Mouse Embryos. Molecular and Cellular Biology 28, 4843–4850 (2008). 10.1128/MCB.02214-07

71 Pham, T. H. M. et al. Lymphatic endothelial cell sphingosine kinase activity is required for lymphocyte egress and lymphatic patterning. Journal of Experimental Medicine 207, 17–27 (2009). 10.1084/jem.20091619

72 Li, J., Chen, K., Zhu, L. & Pollard, J. W. Conditional deletion of the colony stimulating factor-1 receptor (c-fms proto-oncogene) in mice. genesis 44, 328–335 (2006). 10.1002/dvg.20219

73 De Togni, P. et al. Abnormal development of peripheral lymphoid organs in mice deficient in lymphotoxin. Science 264, 703–707 (1994). 10.1126/science.8171322

74 Madisen, L. et al. A robust and high-throughput Cre reporting and characterization system for the whole mouse brain. Nature Neuroscience 13, 133–140 (2010). 10.1038/nn.2467

75 Rickert, R. C., Roes, J. & Rajewsky, K. B lymphocyte-specific, Cre-mediated mutagenesis in mice. Nucleic Acids Res 25, 1317–1318 (1997). 10.1093/nar/25.6.1317

76 Bazigou, E. et al. Genes regulating lymphangiogenesis control venous valve formation and maintenance in mice. The Journal of Clinical Investigation 121, 2984–2992 (2011). 10.1172/JCI58050

77 Lee, D. D. et al. ADAPT-3D:accelerated deep adaptable processing of tissue for 3-dimensional fluorescence tissue imaging for research and clinical settings. Sci Rep 15, 31841 (2025). 10.1038/s41598-025-16766-z

78 Iwakiri, Y., Cadelina, G., Sessa, W. C. & Groszmann, R. J. Mice with targeted deletion of eNOS develop hyperdynamic circulation associated with portal hypertension. American Journal of Physiology-Gastrointestinal and Liver Physiology 283, G1074–G1081 (2002). 10.1152/ajpgi.00145.2002

79 Tsutsui, H., Karasawa, S., Shimizu, H., Nukina, N. & Miyawaki, A. Semi-rational engineering of a coral fluorescent protein into an efficient highlighter. EMBO Rep 6, 233–238 (2005). 10.1038/sj.embor.7400361

80 Bankhead, P. et al. QuPath: Open source software for digital pathology image analysis. Scientific Reports 7, 16878 (2017). 10.1038/s41598-017-17204-5

