## Supplementary Material for "Tissue folds organize colon lymphatics to channel interstitial outflow and promote resilience against inflammatory swelling"

### Supplementary Videos

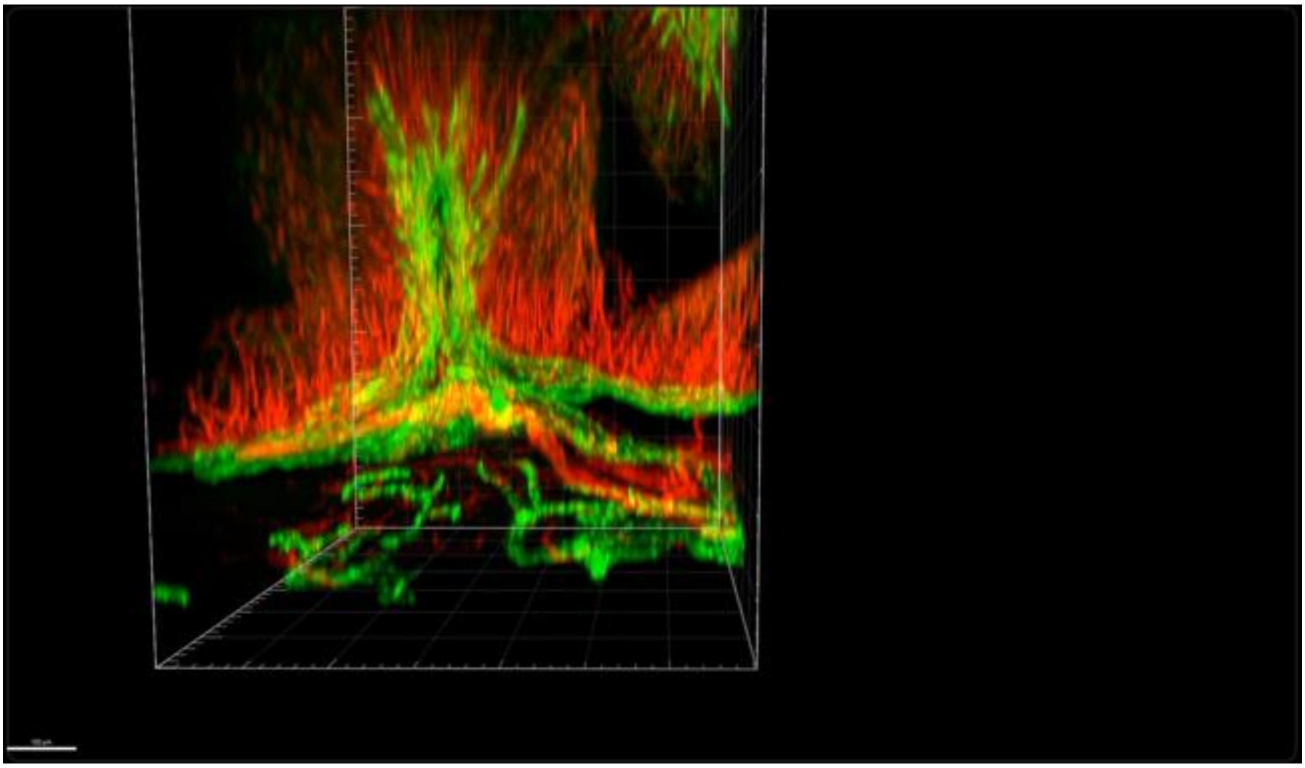

**Supplementary Video 1 | Three-dimensional organization of the colonic lymphatic vasculature and colon tissue folds**

Three-dimensional whole-mount light-sheet microscopy reconstruction of a cleared proximal colon from a *Prox1*-GFP reporter mouse, showing lymphatic vessels (*Prox1*-GFP, green) and intravenously administered DyLight 649-tomato lectin labelling blood vessels (red). The video illustrates the non-uniform distribution of mucosal lymphatic vessels, with dense lymphatic capillary networks enriched within luminal-facing tissue folds. Rotation of the dataset highlights the spatial separation between the superficial mucosal lymphatic plexus and the more uniform lymphatic network within the muscularis externa.

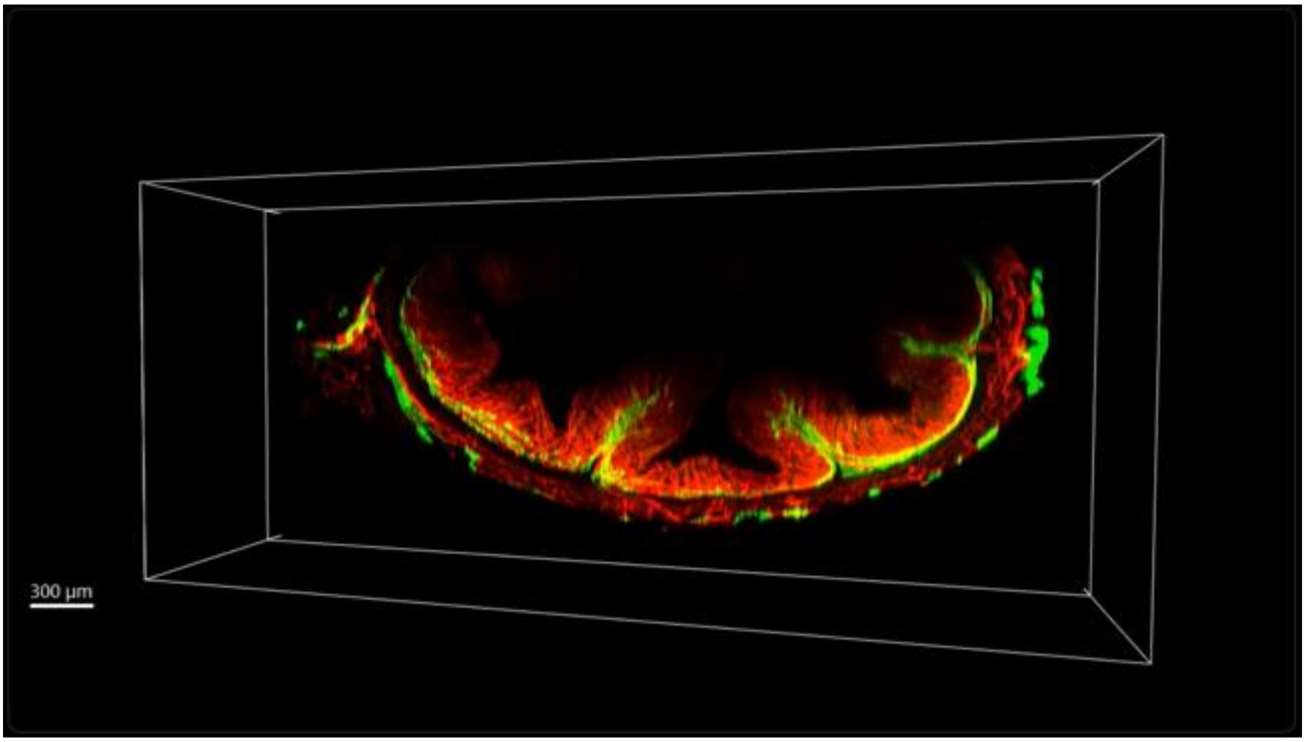


**Supplementary Video 2 | Fold-associated interstitial spaces and vascular organization**

Large-scale three-dimensional whole-mount confocal visualization of a cleared single hemisphere of the colon from a *Prox1*-GFP reporter mouse. The fly-through illustrates the spatial arrangement of $Prox1^+$ lymphatic vessels (*Prox1*-GFP, green) and intravenously administered DyLight 649-tomato lectin-labelled blood vessels (red) lining the mucosal infoldings. The video shows that lymphatic vessels are more prominent and form branched networks within regions corresponding to colon tissue folds.

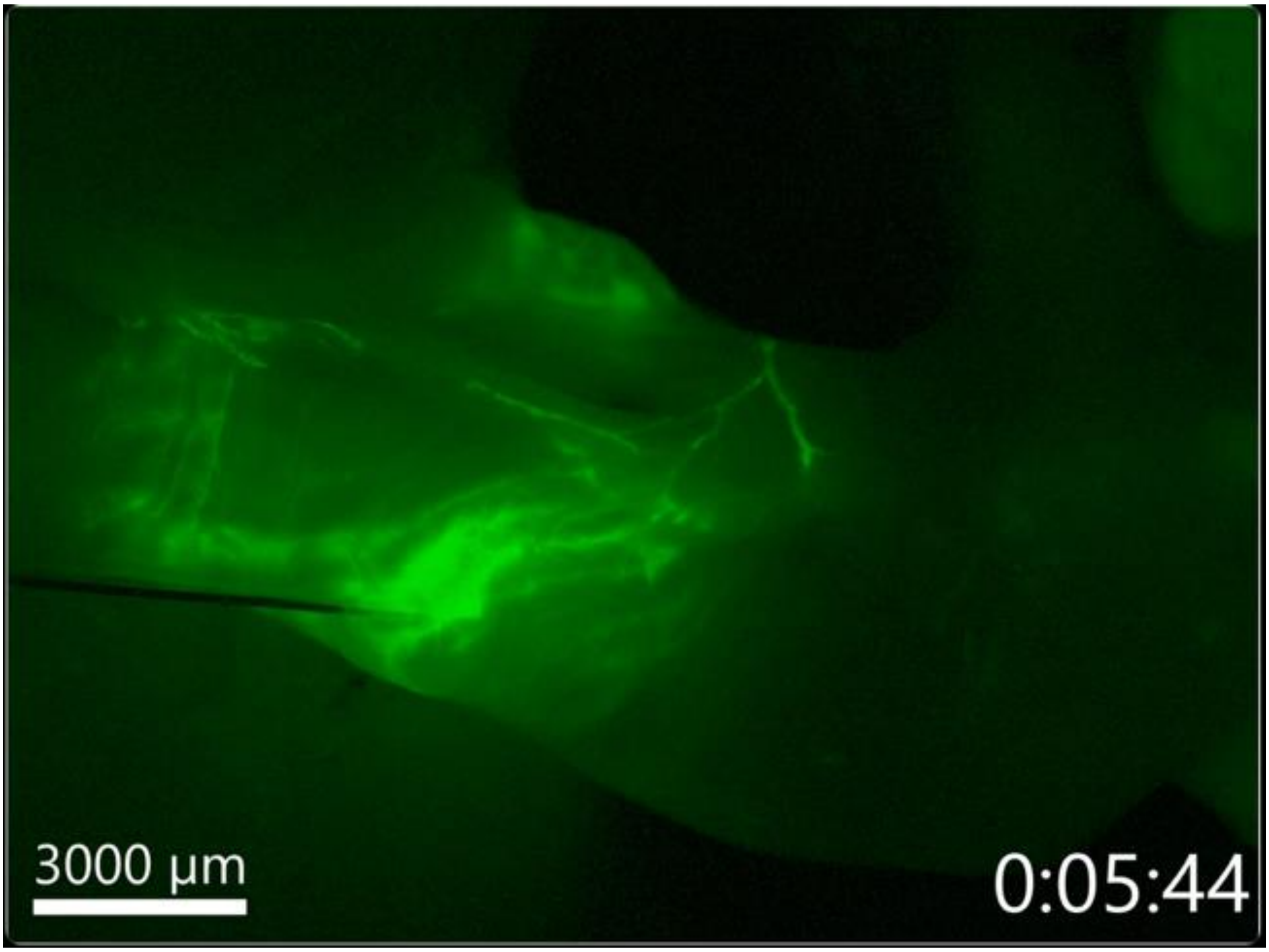


**Supplementary Video 3 | Fluorescent tracer microinjection outlines the colonic drainage outflow pathway**

Intravital time-lapse recording of the proximal colon during microinjection of Alexa 555-ovalbumin (OVA, green) into the colonic wall highlights that interstitial outflow is non-uniform but follows pre-existing tissue drainage pathways. The tracer can be seen exiting the colon into the mesenteric lymphatic vessels and then reaching the draining lymph node.

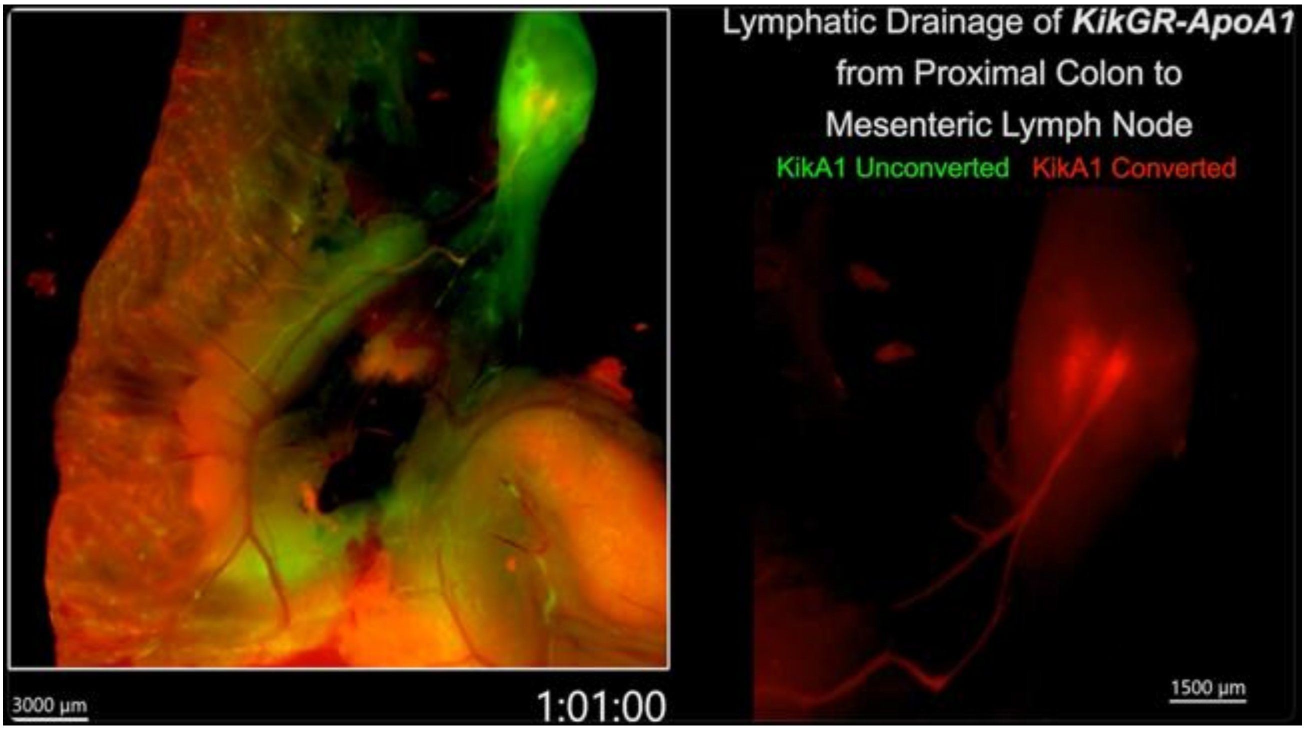


**Supplementary Video 4 | Geometry-associated routing of endogenous macromolecules revealed by KikA1 photoconversion**

Intravital time-lapse recording of the proximal colon in a mouse expressing the endogenous macromolecular reporter KikA1 (green, unconverted). Following localized luminal photoconversion using a UV light source, converted KikA1 (red) accumulates in stripe-like patterns aligned with colon tissue fold geometry. The video tracks the movement of converted KikA1 (red) from the colonic interstitium to the draining mesenteric lymph node via the mesenteric lymphatic vessels. Insert presents a higher magnification of the afferent lymphatic vessel entering the draining lymph node. The cecum in the bottom right of the image appears red prior to photoconversion due to autofluorescent stool.

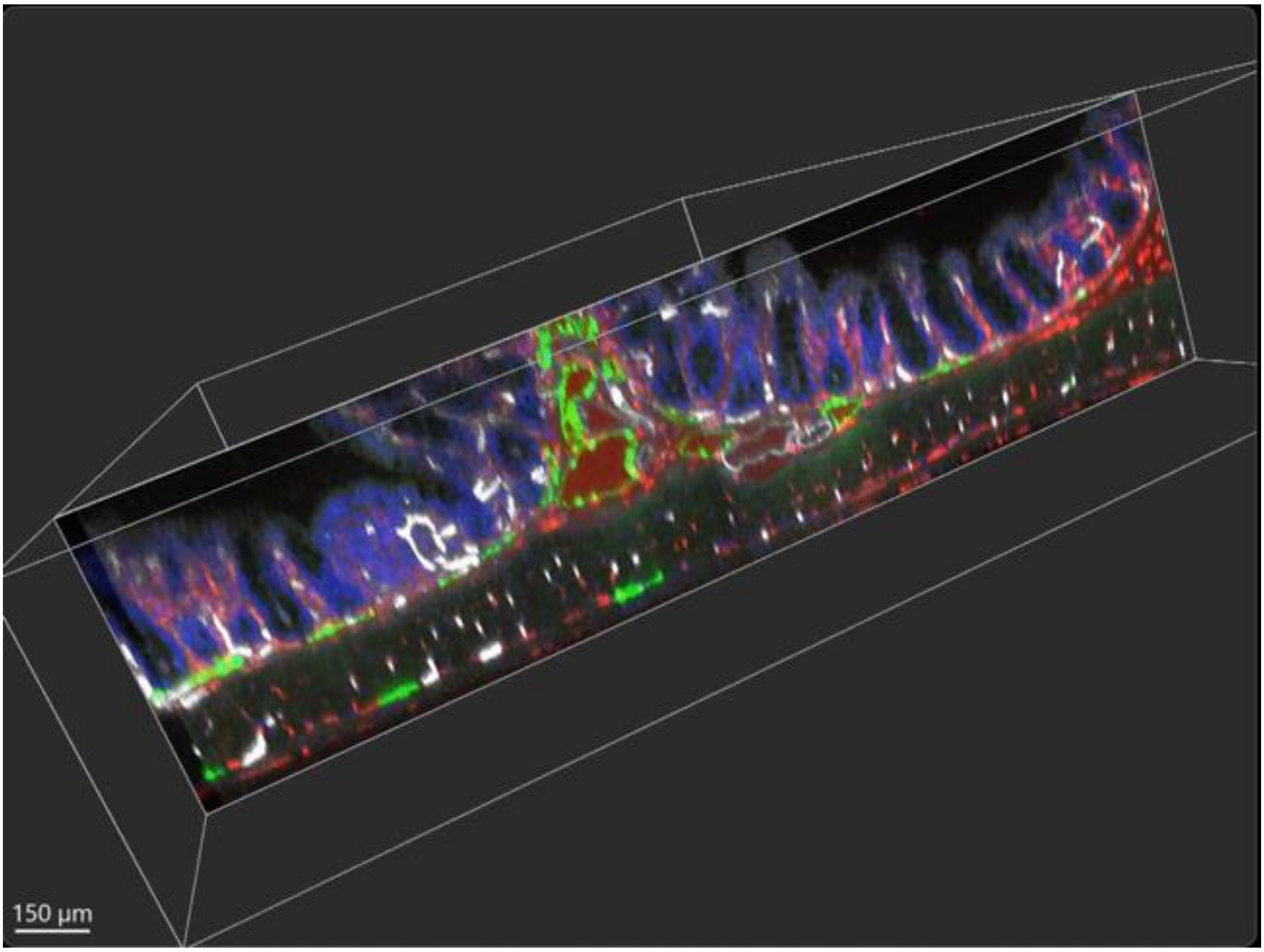


**Supplementary Video 5 | Enrichment of macrophages within fold-associated interstitial compartments (1)**

Three-dimensional whole-mount confocal reconstruction of a cleared colon tissue fold from a *Prox1*-GFP reporter mouse, highlighting lymphatic vessels (*Prox1*-GFP, green), along with intravenously administered DyLight 649-tomato lectin to label blood vessels (white). The tissue was stained for CD115 (CSF1R, red) and nuclei (DAPI, blue). This digital cross section fly-through shows the distribution of $CD115^{+}$ cells throughout the colon at high resolution, and a high density of macrophages is localized within fold-associated submucosal regions.

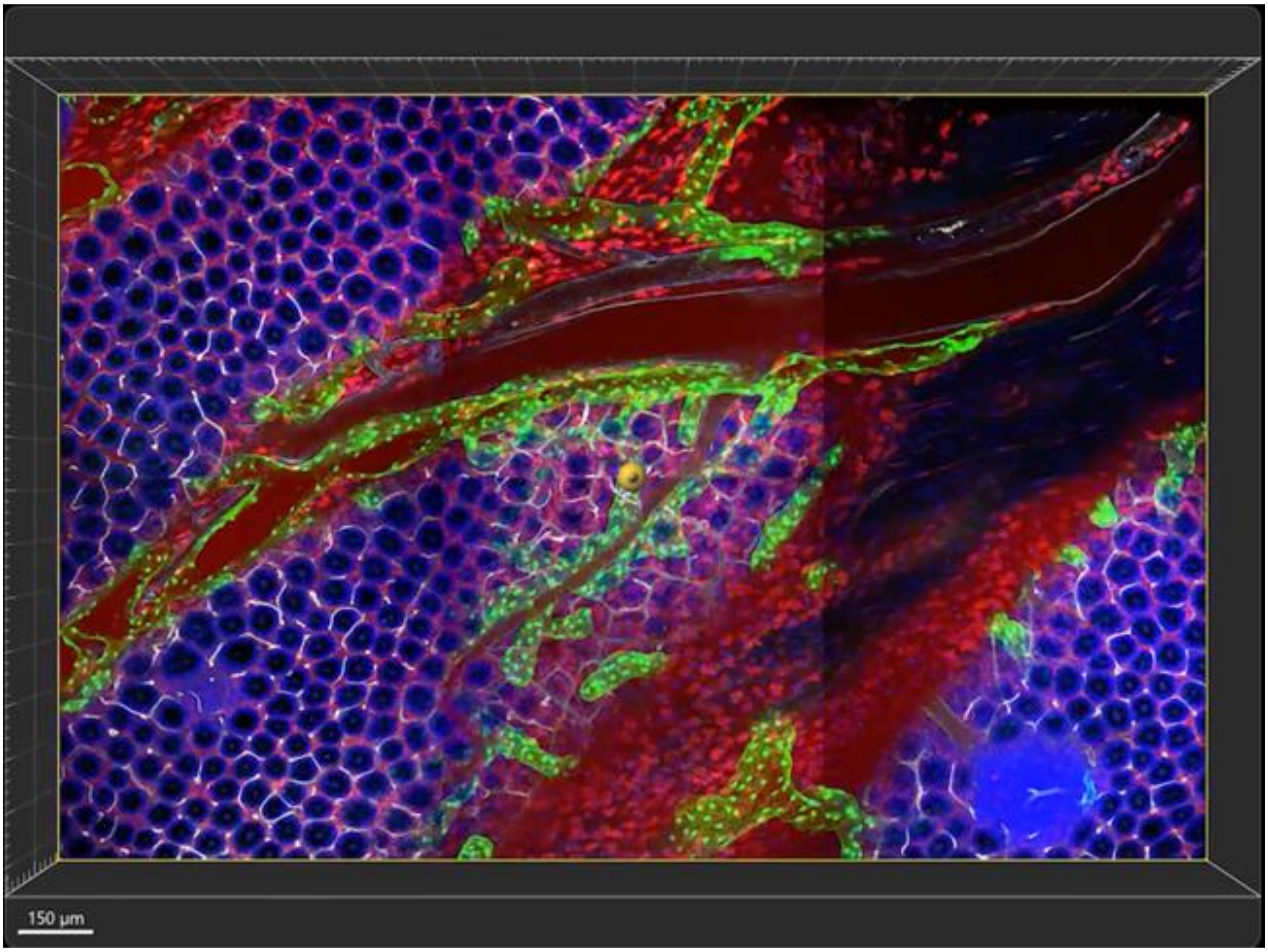


**Supplementary Video 6 | Enrichment of macrophages within fold-associated interstitial compartments (2)**

Three-dimensional whole mount confocal reconstruction of a cleared colon tissue fold from a *Prox1*-GFP reporter mouse, highlighting lymphatic vessels (*Prox1*-GFP, green), along with lectin to label blood vessels (white), CD115 for macrophages (CSF1R, red) and DAPI for nuclei (blue). This is an alternative view from Supplementary Video 5, depicting a fly-through from the serosa towards the lumen of the colon.

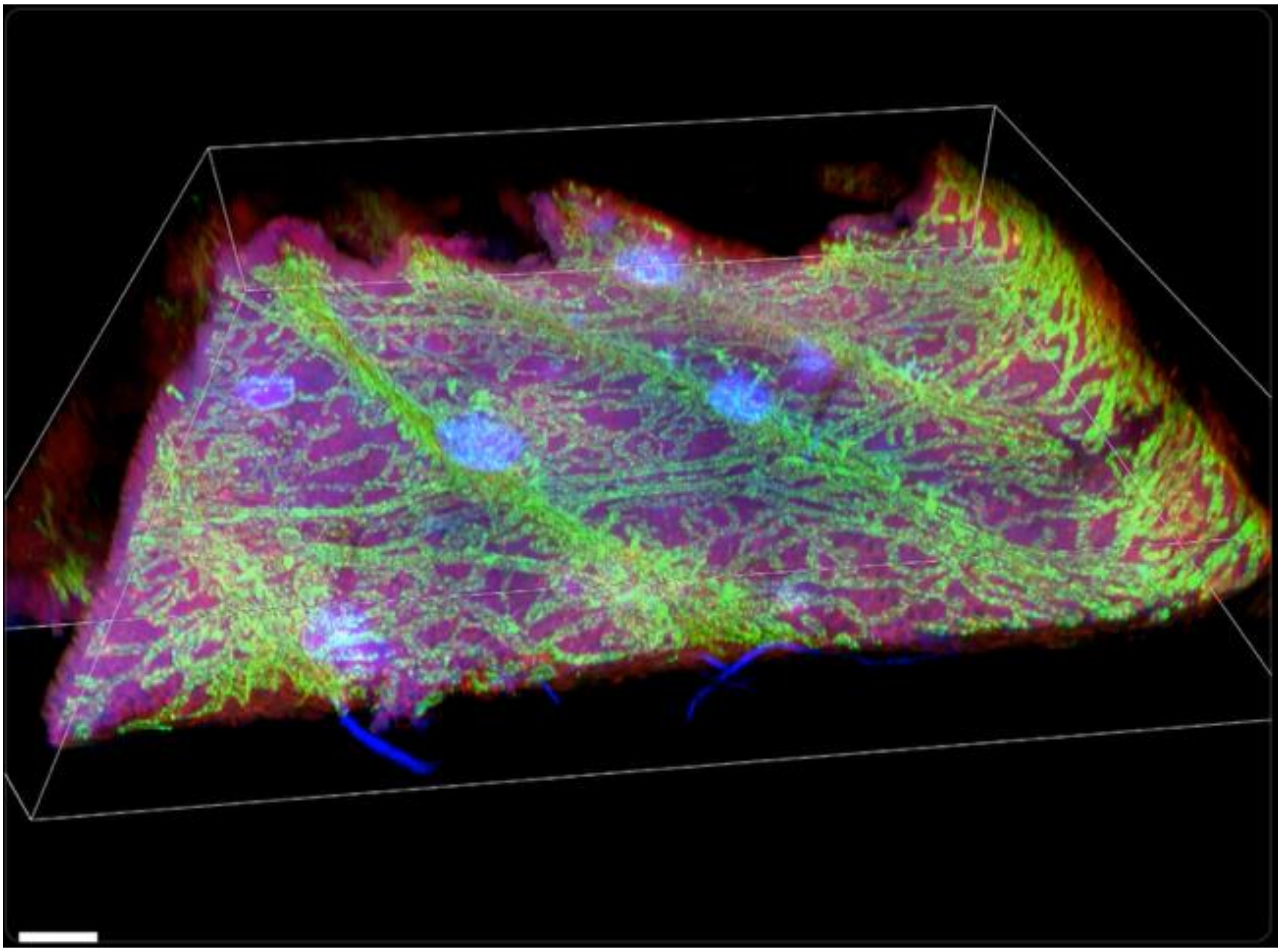

**Supplementary Video 7 | Spatial relationship between fold-associated lymphoid aggregates and lymphatic vessels**

Three-dimensional whole-mount confocal reconstruction of a cleared colon tissue fold from a *Prox1*-GFP reporter mouse, highlighting lymphatic vessels (*Prox1*-GFP, green). The tissue was stained for CD115 (CSF1R, red) and nuclei (DAPI, blue). The video demonstrates the recurrent positioning of lymphoid aggregates within tissue folds and their close association with surrounding lymphatic capillaries.

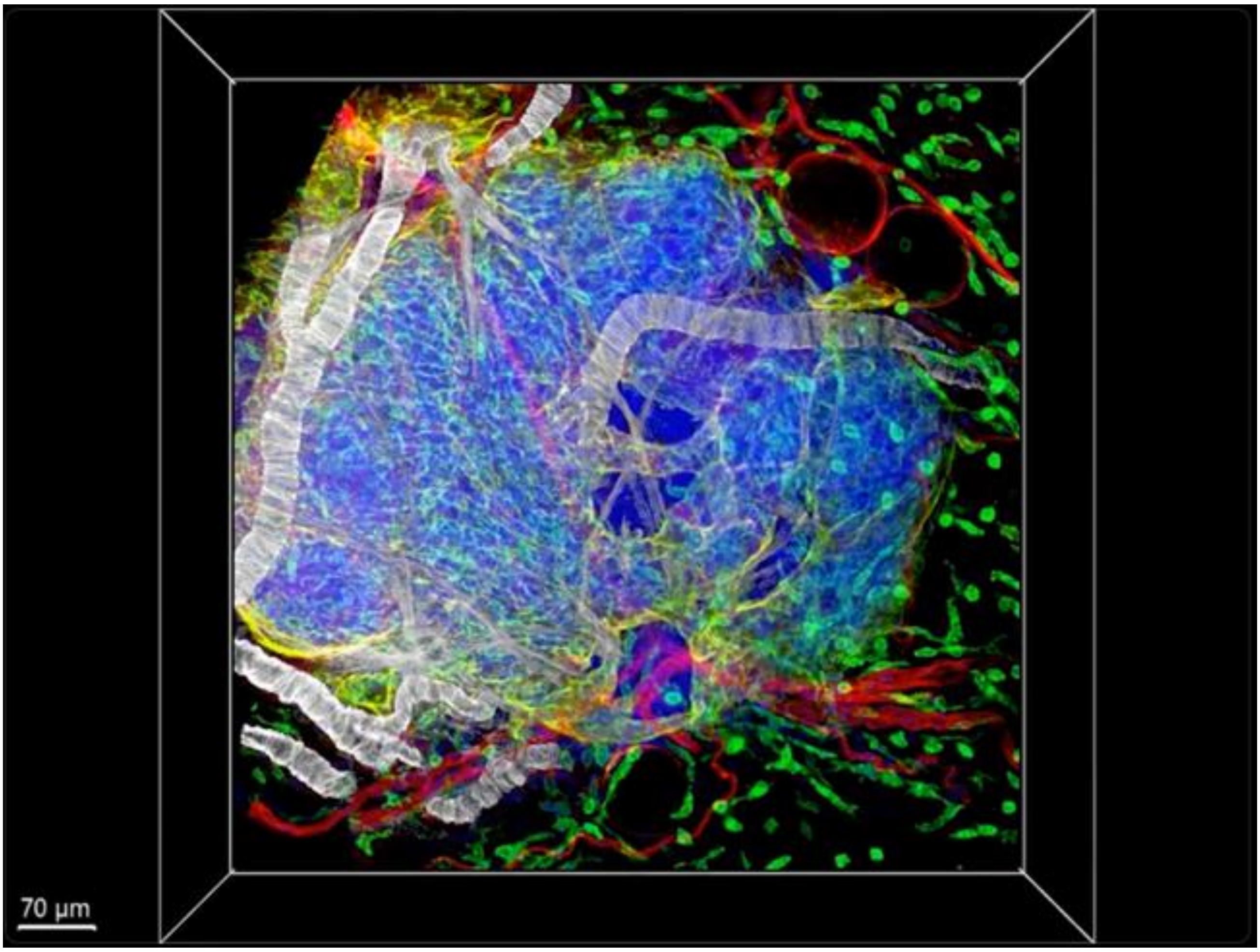


**Supplementary Video 8 | Human colonic lymphoid follicle associated with lymphatic vessels and $LYVE1^+$ macrophages (1)**

Three-dimensional whole-mount confocal reconstruction of a cleared human colonic lymphoid follicle stained with alpha-smooth muscle actin (white), LYVE1 (green), podoplanin (red) and DAPI (blue), highlights the close association between the lymphatic vessels lining the base of the follicle and $LYVE1^+$ macrophages that are near this region.

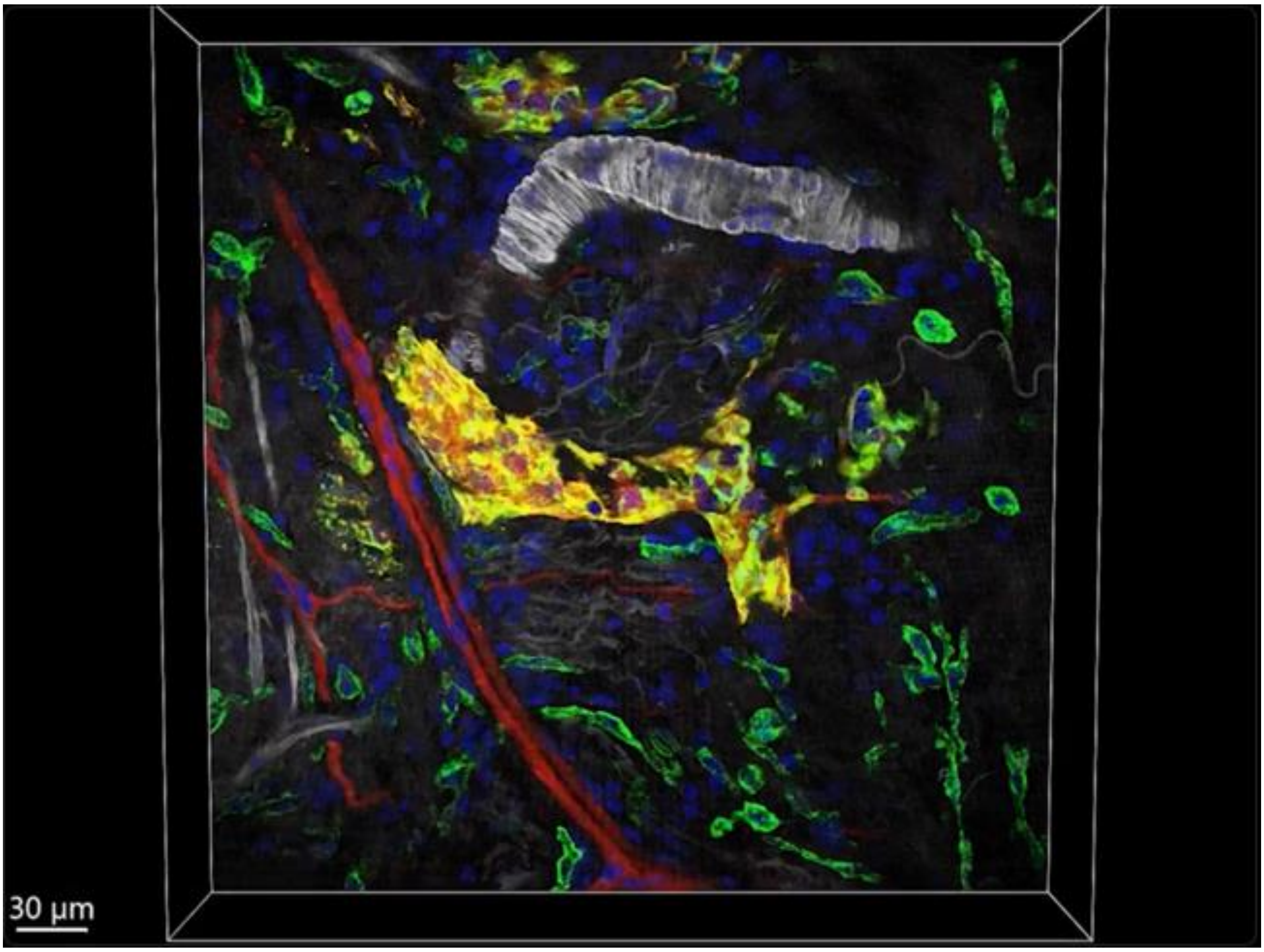


**Supplementary Video 9 | Human colonic lymphoid follicle associated with lymphatic vessels and $LYVE1^+$ macrophages (2)**

Three-dimensional whole-mount confocal reconstruction of a cleared human colonic lymphoid follicle stained with alpha-smooth muscle actin (white), LYVE1 (green), podoplanin (red), and DAPI (blue), further magnified reconstruction of the base of the follicle seen in Supplementary Video 8.
